# Peroxisomal RELOTACs use chemically induced proximity to redirect protein localization and rewire cellular function

**DOI:** 10.64898/2026.12.21.775306

**Authors:** Victoria Cochran Xie, Felipe de Sousa e Melo, Sajjan Koirala, Patrick Ryan Potts

## Abstract

Protein mislocalization contributes to numerous human diseases, including cancer, neurodegenerative disorders, and rare genetic diseases. One example is primary hyperoxaluria type 1 (PH1), in which a subset of cases involves mistargeting of alanine:glyoxylate aminotransferase (AGT) from peroxisomes to mitochondria. To explore the therapeutic opportunities of restoring or changing protein subcellular localization, we develop Relocalization-Targeting Chimeras (RELOTACs), a class of induced proximity therapeutics that redirects subcellular localization of proteins. We demonstrate that peroxisomal RELOTACs can restore the localization of a PH1-associated AGT variant and alter the metabolic functions of peroxisomes. Moreover, we show that redirecting proteins to compartments where they do not normally reside can rewire cellular biology. For example, targeting the non-peroxisomal glutathione peroxidases GPX1 and GPX4 to peroxisomes reduces peroxisomal and cellular reactive oxygen species levels. Together, these findings establish targeted protein relocalization to peroxisomes or other organelles as a therapeutic opportunity by which to restore mislocalized protein function and rewire cellular processes.

## INTRODUCTION

Chemically induced proximity (CIP) has emerged as a promising therapeutic approach that expands drug discovery beyond occupancy-driven pharmacology by enabling programmable control of protein fate and function through induced molecular interactions. The most established application of CIP has been targeted protein degradation, in which bifunctional or molecular glue small molecules recruit proteins of interest to E3 ubiquitin ligases, triggering ubiquitination and subsequent proteasomal degradation^1–4^. More recently, induced proximity has expanded beyond targeted degradation to recruit a diverse repertoire of enzymatic and non-enzymatic cellular effectors, including kinases, phosphatases, acetyltransferases, and components of intracellular trafficking pathways, thereby broadening its capacity to reprogram protein function^5–9^. Despite these advances, the potential of induced proximity to programmably relocalize proteins to defined subcellular compartments has remained relatively underexplored.

Precise subcellular localization is a fundamental determinant of protein function, and its disruption contributes to a broad spectrum of human diseases (Table 1)^10–13^. Disease-associated protein mislocalization can arise through diverse mechanisms, including mutations that disrupt native localization signals, create aberrant targeting sequences, or alter protein-protein interactions that govern subcellular trafficking. Restoring proper protein localization therefore represents an attractive therapeutic strategy. More broadly, compartment-specific protein relocalization offers new opportunities to reprogram protein function. Relocalizing proteins away from their native cellular environment can functionally inhibit their activity, as exemplified by LYTACs, LYMTACs, and MrTACs^14–16^. Conversely, directing proteins to specific compartments could restore physiological function or confer new activities. For instance, functional protein insufficiency could be addressed by recruiting endogenous, functionally analogous proteins to the compartment where their activity is needed. Moreover, because protein function is inherently dependent on its subcellular context, altering protein localization provides an opportunity to endow novel biological activities or rewire existing cellular pathways or environments. Together, these opportunities highlight the need for technologies that enable programmable, selective, and compartment-specific control of protein localization.

**Table 1.**
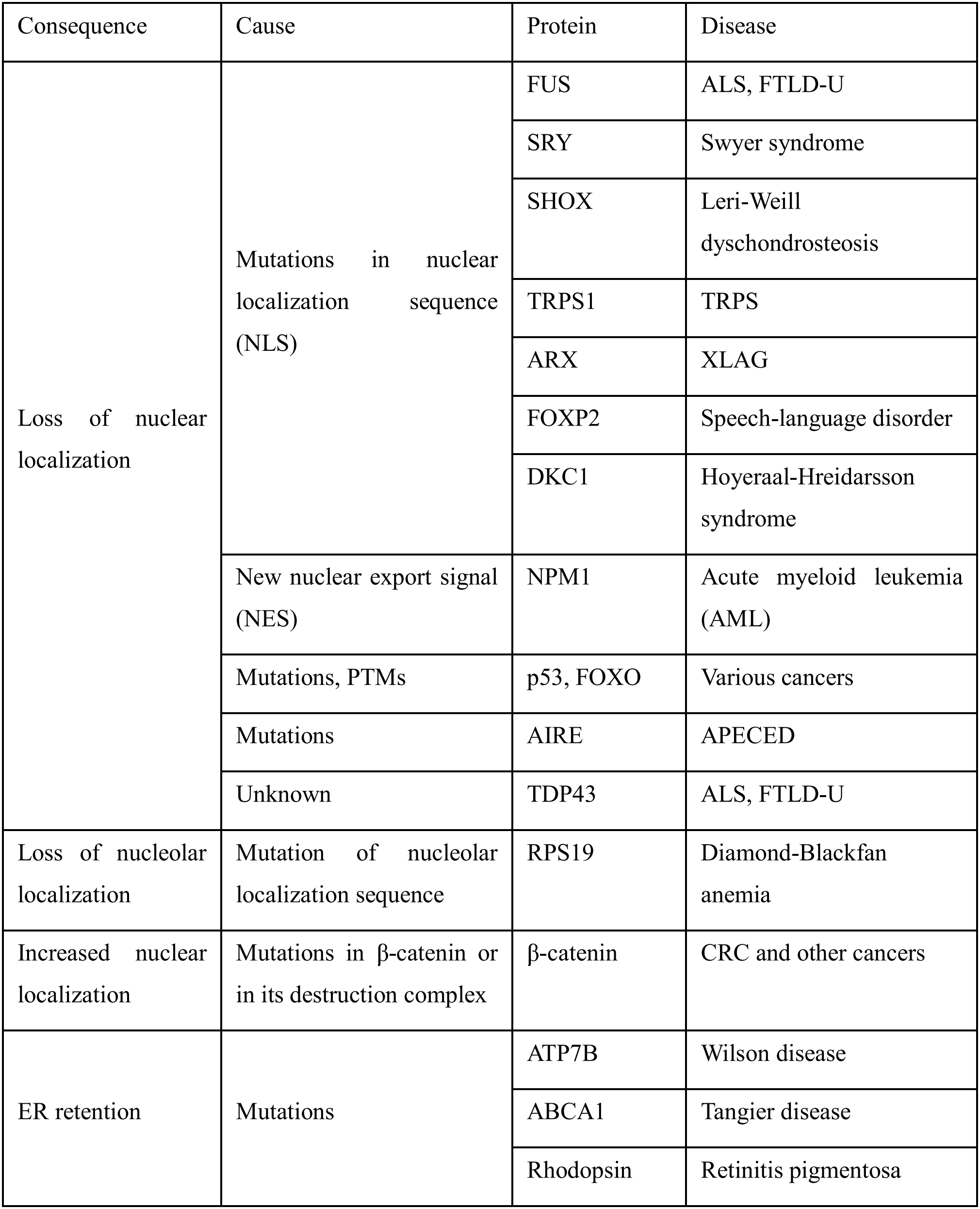
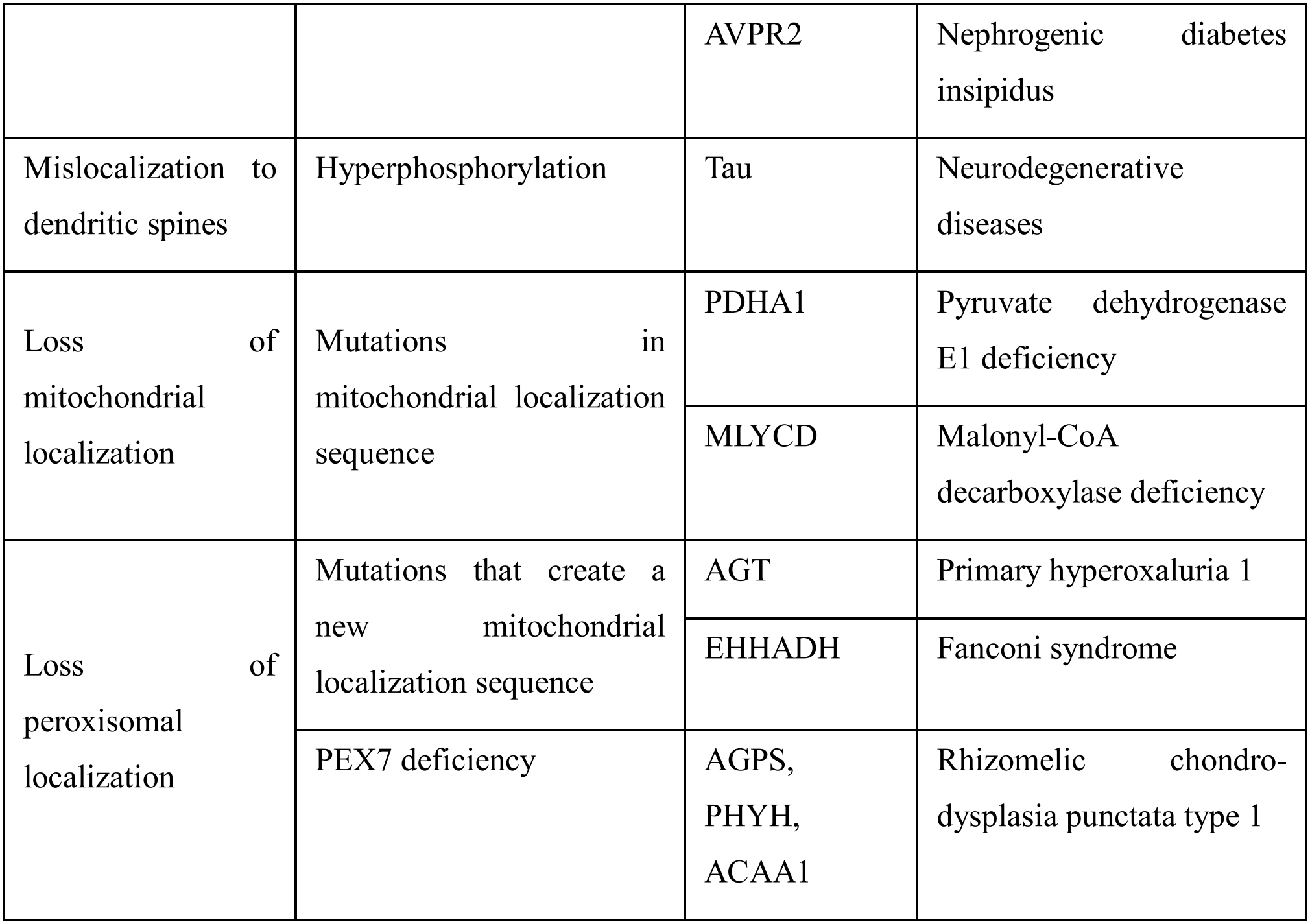
Selected examples of diseases caused by protein mislocalization.

| Consequence | Cause | Protein | Disease |
|---|---|---|---|
| Loss of nuclear localization | Mutations in nuclear localization sequence (NLS) | FUS | ALS, FTLD-U |
|  |  | SRY | Swyer syndrome |
|  |  | SHOX | Leri-Weill dyschondrosteosis |
|  |  | TRPS1 | TRPS |
|  |  | ARX | XLAG |
|  |  | FOXP2 | Speech-language disorder |
|  |  | DKC1 | Hoyeraal-Hreidarsson syndrome |
|  | New nuclear export signal (NES) | NPM1 | Acute myeloid leukemia (AML) |
|  | Mutations, PTMs | p53, FOXO | Various cancers |
|  | Mutations | AIRE | APECED |
|  | Unknown | TDP43 | ALS, FTLD-U |
| Loss of nucleolar localization | Mutation of nucleolar localization sequence | RPS19 | Diamond-Blackfan anemia |
| Increased nuclear localization | Mutations in β-catenin or in its destruction complex | β-catenin | CRC and other cancers |
| ER retention | Mutations | ATP7B | Wilson disease |
|  |  | ABCA1 | Tangier disease |
|  |  | Rhodopsin | Retinitis pigmentosa |
|  |  | AVPR2 | Nephrogenic diabetes insipidus |
| Mislocalization to dendritic spines | Hyperphosphorylation | Tau | Neurodegenerative diseases |
| Loss of mitochondrial localization | Mutations in mitochondrial localization sequence | PDHA1 | Pyruvate dehydrogenase E1 deficiency |
|  |  | MLYCD | Malonyl-CoA decarboxylase deficiency |
| Loss of peroxisomal localization | Mutations that create a new mitochondrial localization sequence | AGT | Primary hyperoxaluria 1 |
|  |  | EHHADH | Fanconi syndrome |
|  | PEX7 deficiency | AGPS, PHYH, ACAA1 | Rhizomelic chondro-dysplasia punctata type 1 |

To date, relatively few studies have explored protein relocalization through chemically induced proximity, with most efforts focused on nuclear import or export^17–19^. These pioneering studies demonstrated the feasibility of induced proximity-mediated protein relocalization but also highlight its current limitations, being largely confined to a small number of compartments and transport mechanisms. To systematically expand the scope of compartment-specific protein relocalization, we first sought to identify intracellular organelles that are intrinsically amenable to chemically induced proximity (Figure S1A). Our central design principle was to identify organelles that naturally support the import or export of fully folded proteins, thereby permitting transport of ligand-bound targets.

Peroxisomes emerged as one promising yet unexplored compartment for utilizing chemically induced proximity-mediated relocalization. Proteins with a C-terminal “SKL” amino acid motif, termed a peroxisomal targeting sequence 1 (PTS1), are imported into peroxisomes by binding to the cytosolic PEX5 receptor and subsequently being trafficked through the peroxisomal import machinery (Figure 1A)^20,21^. A smaller number of proteins with an N-terminal peroxisomal targeting sequence 2 (PTS2) can also be imported by binding to PEX5/PEX7. Furthermore, proteins can naturally exploit a “piggyback” mechanism to transport into peroxisomes, whereby they enter peroxisomes by binding to a protein with a PTS1 and “piggyback” along with it and PEX5 across the peroxisomal pore^22,23^.

**Figure 1.**
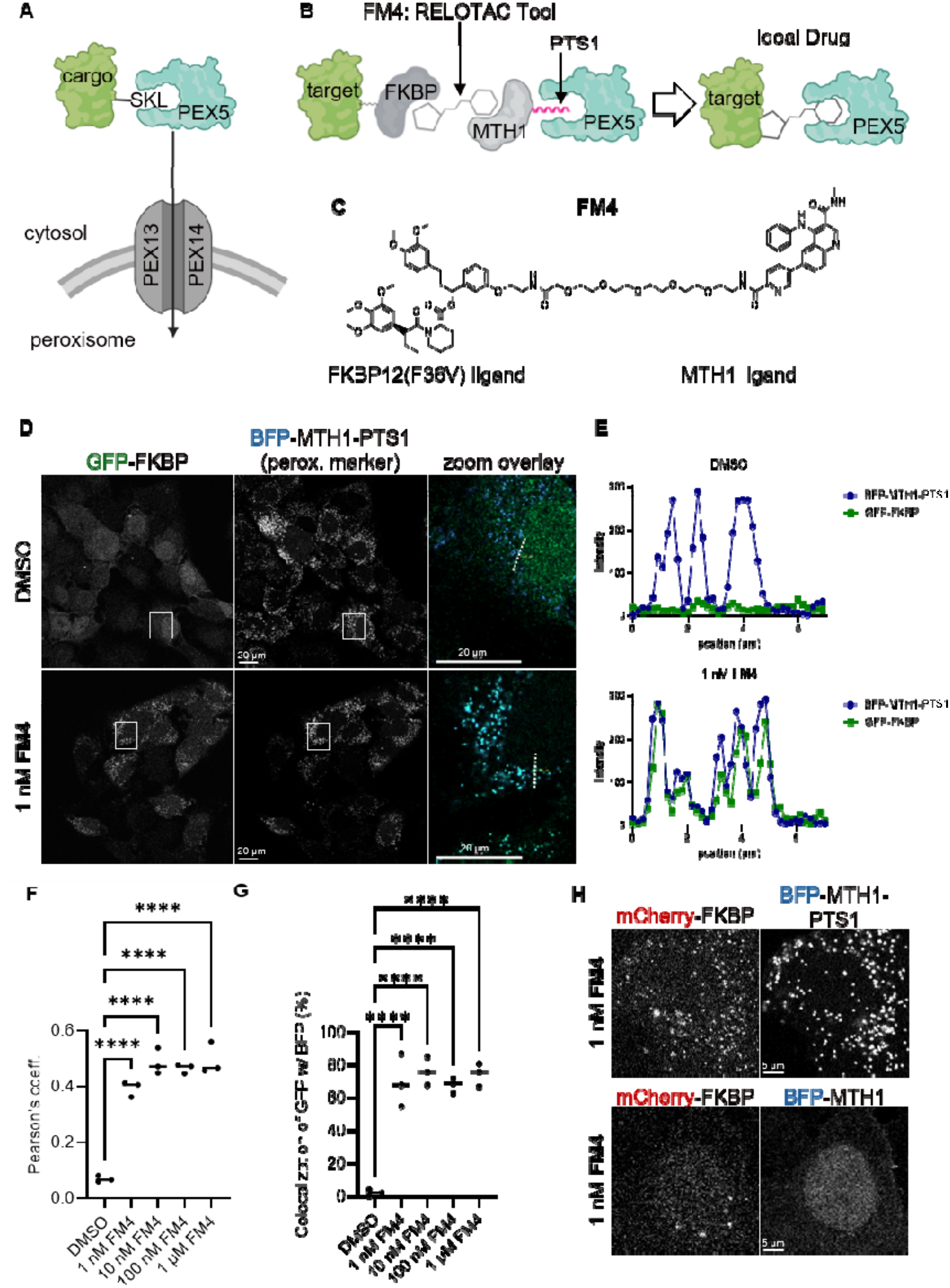
Chemically induced proximity can transport proteins from the cytosol to peroxisomes. **A)** Diagram of how proteins are imported into peroxisomes. **B)** Schematic detailing how the tool compound (FM4) works as a heterobifunctional small molecule (hSM) to dimerize FKBP and MTH1 such that the target is recruited to PEX5 via a PTS1 attached to MTH1. The tool system functions as a precursor to an ideal drug where a target is recruited to PEX5 directly in order to correctly localize it. **C)** Structure of the FM4 compound, which consists of an FKBP(F36V) ligand linked to an MTH1 ligand via a four PEG linker. **D)** Representative images of stable U2OS cells expressing GFP-FKBP and BFP-MTH1-PTS1 after 24 hours of DMSO (top row) or FM4 (bottom row) treatment. Left column: GFP channel. Center column: BFP channel. Right column: zoomed in section and overlay of GFP and BFP channels. **E)** Intensity of GFP and BFP channels along the line illustrated in the right column image in **D**. **F,G)** Pearson’s correlation coefficient **(F)** and colocalization of GFP with BFP **(G)** of the cells treated with various concentrations of FM4 for 24 hours. Each dot represents the quantification from one image, and line indicates median. Significance calculated via one-way ANOVA, ∗∗∗∗ = p ≤ 0.0001. See Figure S3 for corresponding images. **H)** Representative images of stable U2OS cells expressing mCherry-FKBP and BFP-MTH1-PTS1 (top row) or mCherry-FKBP and BFP-MTH1 (bottom row) after 24 hours treatment with 1 nM FM4 followed by subsequent fixation.

Encouraged by this physiological mechanism, we sought to validate whether chemically induced proximity could relocalize proteins to peroxisomes. Due to a lack of ligands for peroxisomal targets and transporters, we employed genetically encoded tool systems whereby proteins of interest are fused to known partners that can be proximally induced by existing chemical matter. After validating import into the peroxisomal lumen, we next explore the modularity of the system. Furthermore, we demonstrate correction of disease-associated protein mislocalization and corresponding functional impact using mutant alanine:glyoxylate aminotransferase (AGT), and we alter the peroxisomal environment through relocalization of GPX1 and GPX4. Together, our studies define general design principles for chemically induced peroxisomal protein relocalization and establish peroxisomal RELOTACs as an exciting avenue for future therapeutic development.

## RESULTS

### Chemically induced proximity enables programmable peroxisomal protein relocalization

A fundamental requirement for compartment-specific protein relocalization is the ability to direct proteins between intracellular compartments in a programmable manner. To establish this capability independent of target ligand discovery, we first employed our previously developed FM4 chemically induced proximity (CIP) platform (Figure 1B, C)^24^. FM4 is a heterobifunctional small molecule that binds FKBP(F36V) and MTH1 simultaneously, driving proximity between genetically encoded fusion proteins. By coupling MTH1 to proteins bearing defined subcellular localization signals, FM4 could enable programmable recruitment of FKBP-tagged cargo proteins to endogenous intracellular transport pathways, providing a modular system for developing and evaluating compartment-specific protein relocalization strategies.

To determine whether FM4 could drive peroxisomal import, we generated stable U2OS cells expressing GFP-FKBP together with BFP-MTH1 fused to the canonical PTS1 (Figure S1B). Fluorescently tagged proteins with a PTS1 have conventionally been used in the field as peroxisomal markers^25–27^, and our BFP-MTH1-PTS1 likewise appeared as small, distinct puncta in the cytosol (Figure 1D). In the absence of FM4, GFP-FKBP was distributed throughout the cytoplasm and nucleus. Addition of FM4 rapidly redistributed GFP-FKBP to the BFP-MTH1-PTS1 puncta, with robust colocalization evident within two hours and maintained for at least twenty-four hours (Figure 1D-G, Figure S1C, S2, S3). Apparent cellular toxicity at 10 µM of FM4 prevented potential observation of a hook effect (Figure S3). FM4-dependent relocalization was also observed in HEK293T and HeLa cells (Figure S4), and a similar hSM with a shorter PEG linker (termed FM2) also induced peroxisomal relocalization (Figure S5). Importantly, peroxisomal relocalization was dependent upon the PTS1 motif, as a BFP-MTH1 control construct lacking a PTS1 motif failed to relocalize to peroxisomes upon FM4 treatment (Figure 1H, Figure S6).

To confirm that our model accurately represented relocalization of GFP-FKBP to peroxisomes, immunofluorescence microscopy was conducted with multiple peroxisomal markers with and without FM4 treatment (Figure 2A, Figure S7). The BFP-MTH1-PTS1 construct colocalized with peroxisomal proteins regardless of treatment (Figure 2B, Figure S7), and GFP-FKBP only colocalized with peroxisomal protein markers upon FM4 treatment (Figure 2C, Figure S7). To validate this result using an orthogonal biochemical method, we performed stringent peroxisomal organelle isolation via PEROXO-IP^28^. In this assay, stable cells were generated such that a peroxisomal membrane protein (PEX26) is tagged with a 3xHA tag facing the cytosol. The crude peroxisomal fraction is isolated via homogenization and centrifugation of the lysate, and the fraction is then incubated with anti-HA magnetic beads to more stringently isolate peroxisomes. We confirmed that BFP-MTH1-PTS1 was always present in the peroxisomal fraction whereas GFP-FKBP only appeared in the peroxisomal fraction under FM4 treatment conditions (Figure 2D).

**Figure 2.**
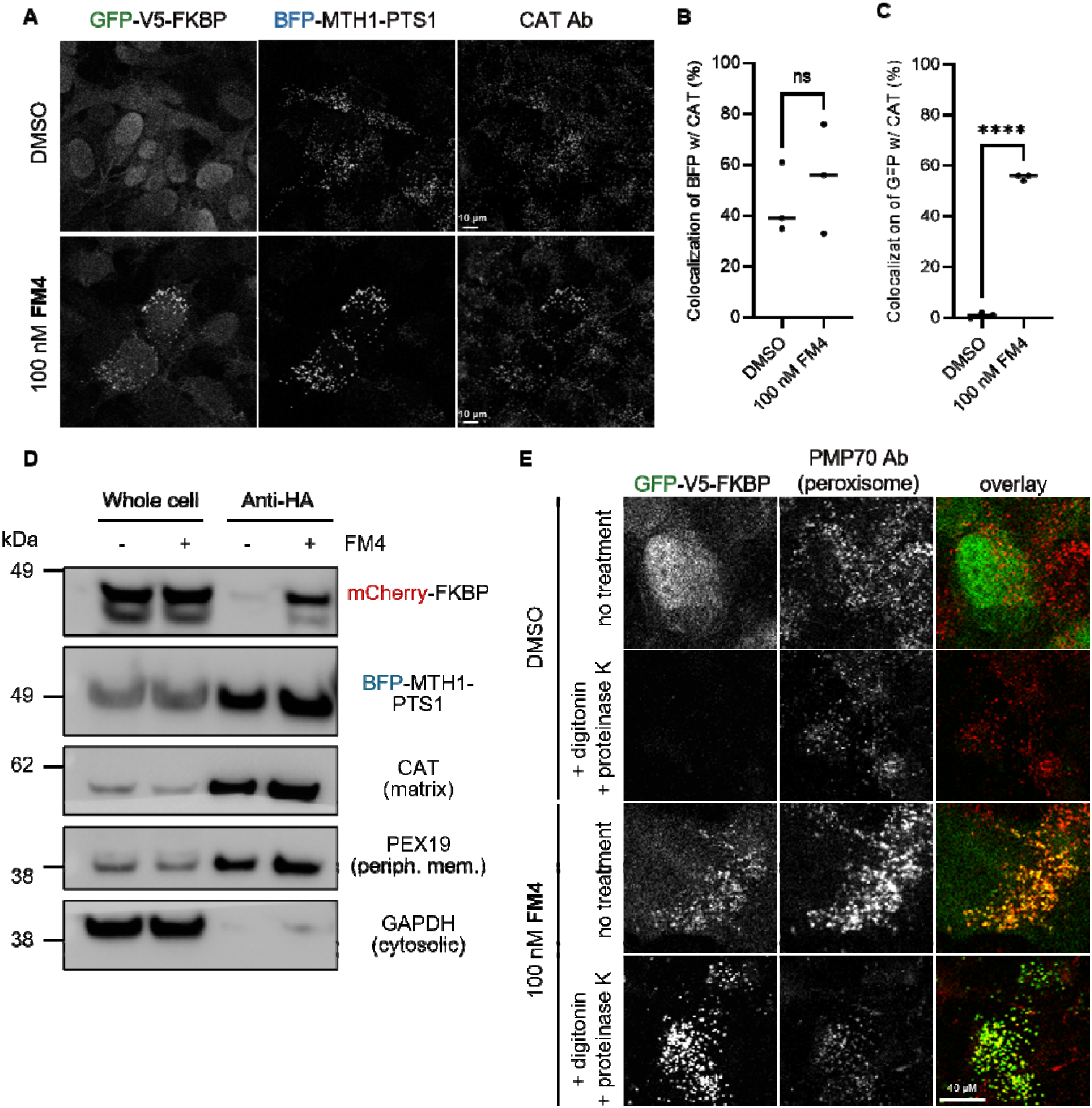
Peroxisomal RELOTACs transport proteins into the peroxisomal lumen. **A)** Representative immunofluorescence images of peroxisomal RELOTAC construct-containing cells imaged after 24 hours of DMSO (top row) or FM4 (bottom row) treatment. Left column: 488 channel, which reads out signal from a mouse V5 antibody plus anti-mouse 488 secondary antibody. Center column: BFP channel. Right column: 594 channel, which reads out signal from a rabbit catalase antibody plus anti-rabbit 594 secondary antibody. **B,C)** Quantification of the percentage of BFP colocalized with CAT signal **(B)** and GFP signal colocalized with CAT signal **(C)** of the cells in **A**. Each dot represents the quantification from one image, and line indicates median. Significance calculated via unpaired t-test, ns = not significant, ∗∗∗∗ = p ≤ 0.0001. **D)** Immunoblot from the biochemical peroxisomal isolation assay using the Peroxo-IP workflow with stable HEK293T cells containing HA-tagged Pex26 and the peroxisomal RELOTAC construct illustrated in Figure S4A. **E)** Representative immunofluorescence images of peroxisomal RELOTAC construct-containing stable U2OS cells imaged after 24 hours of DMSO or 100 nM FM4 treatment followed by fixation alone or treatment with digitonin and proteinase K prior to fixation. Left column: 488 channel, which reads out a mouse V5 antibody plus anti-mouse 488 secondary antibody. Center column: 594 channel, which reads out a rabbit PMP70 antibody plus anti-rabbit 594 secondary antibody. Right column: overlay.

We next asked whether recruited proteins merely associated with the peroxisomal membrane or were actively imported into the peroxisomal lumen. To directly assess luminal import, we performed protease protection assays in both immunofluorescent and biochemical peroxisomal isolation experiments. Immunofluorescence was done in combination with selective membrane permeabilization conditions in accordance with previous literature^29^. Whereas GFP-FKBP signal was eliminated by digitonin plus proteinase K treatment in control cells, FM4-treated cells retained punctate GFP-FKBP fluorescence following plasma membrane permeabilization and cytosolic protein digestion, indicating that relocalized GFP-FKBP had been translocated across the peroxisomal membrane into the protected lumen (Figure 2E, Figure S8). Protease protection assays performed on crudely isolated peroxisomes similarly confirmed that relocalized cargo resided within the lumen rather than remaining associated with the cytoplasmic surface (Figure S9). Together, these orthogonal imaging and biochemical approaches establish that chemically induced proximity is capable of transporting folded cytosolic proteins across the peroxisomal membrane.

### The peroxisomal RELOTAC model system is modular

Because non-inhibitory ligands for the endogenous peroxisomal transporter PEX5 are not currently available, we explored whether abundant luminal proteins could instead serve as endogenous piggyback partners for future RELOTAC development. EHHADH and ACOX1, two abundant peroxisomal enzymes containing canonical C-terminal PTS1 sequences, each efficiently recruited GFP-FKBP to peroxisomes following FM4 treatment (Figure 3A-C, Figure S10-12). Similar to the experiments with the BFP-MTH1-PTS1 construct, as little as 1 nM FM4 was sufficient to relocalize GFP-FKBP to peroxisomes using either the BFP-MTH1-EHHADH or BFP-MTH1-ACOX1 construct, and time course imaging revealed relocalization took place within 2 hours of compound addition (Figure 3D, Figure S11B and S12B). These findings identify endogenous peroxisomal cargo proteins as viable piggyback transporters and establish an additional design strategy for future therapeutic RELOTACs.

**Figure 3.**
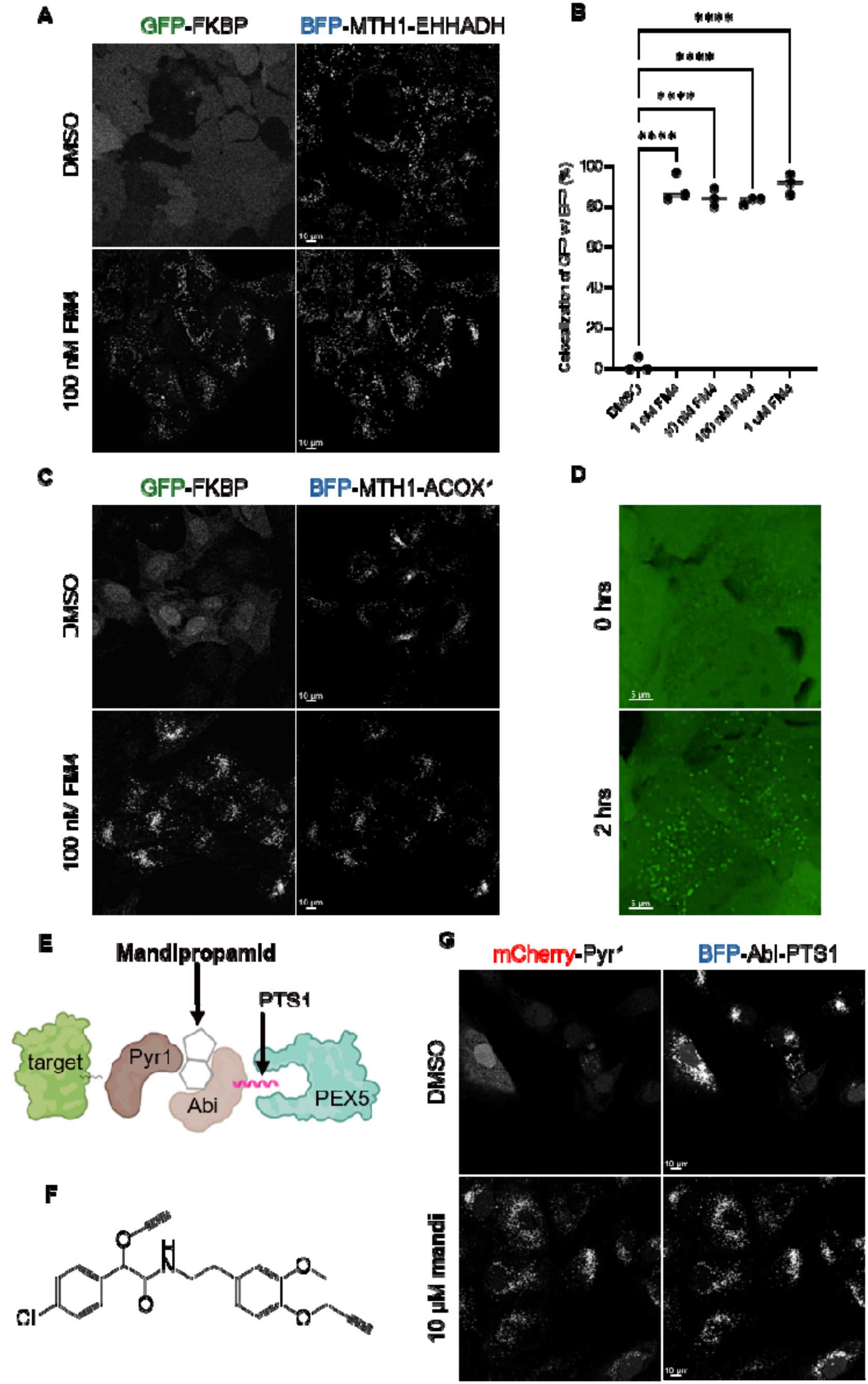
Peroxisomal RELOTACs consist of modular components.A,C) Representative images of stable U2OS cells expressing GFP-FKBP and BFP-MTH1-EHHADH **(A)** or BFP-MTH1-ACOX1 **(C)** after 24 hours of DMSO (top row) or FM4 (bottom row) treatment. Left column: GFP channel. Right column: BFP channel. **B)** Quantification of the percentage of GFP colocalized with BFP in the cells in **A**. Each dot represents the quantification from one image, and line indicates median. Significance calculated via one-way ANOVA, ∗∗∗∗ = p ≤ 0.0001. **D**) Time course imaging of stable U2OS cells expressing the ACOX1 RELOTAC construct after treatment with 100 nM FM4. **E)** Schematic detailing how mandipropamid functions as a molecular glue to dimerize Pyr1 and Abi such that the target is recruited to PEX5 via a PTS1 attached to ABI. **F)** Structure of mandipropamid. **G)** Representative images of stable U2OS cells expressing mCherry-Pyr1 and BFP-Abi-PTS1 after 4 hours of DMSO (top row) or mandipropamid (bottom row) treatment. Left column: mCherry channel. Right column: BFP channel.

To demonstrate the generalizability of RELOTACs, we wanted to employ an orthogonal CIP system. We chose to utilize the mandipropamid-inducible Pyr1-Abi CIP pair as mandipropamid is commercially-available, and the system functions more like a molecular glue than a heterobifunctional small molecule (Figure 3E, F)^30^. We therefore generated stable U2OS cells expressing mCherry-Pyr1 together with BFP-Abi-PTS1 (Figure S13A). We similarly saw that BFP-Abi-PTS1 appeared as small cytosolic puncta, and colocalization of mCherry-Pyr1 with BFP-Abi-PTS1 only occurred upon mandipropamid addition (Figure 3G, Figure S13). Collectively, these studies demonstrate that compartment-specific protein relocalization extends beyond nucleo-cytoplasmic and lysosomal transport and establish the peroxisome as another programmable destination for induced proximity therapeutics.

### Peroxisomal RELOTACs can restore a functional but mislocalized disease-relevant protein

Having established that RELOTACs can direct proteins into the peroxisomal lumen, we next asked whether this capability could be harnessed to correct disease-associated protein mislocalization. Primary Hyperoxaluria Type 1 (PH1) provides a stringent therapeutic test because a subset of PH1-associated AGT variants can promote mitochondrial mistargeting, reducing AGT localization to its native peroxisomal location^31–33^. This predominantly occurs in patients with the *AGXT* minor haplotype, which is present in about 20% of the Caucasian population and encodes for an AGT protein with a weak mitochondrial targeting sequence, AGT(P11L,I340M) (Figure S14A)^32^. Additional mutations, such as G170R further strengthens AGT mitochondrial localization. As a result, glyoxylate accumulates in peroxisomes and diffuses into the cytosol, where it is then oxidized into oxalate by the LDH enzyme (Figure 4A)^33^. Because the body cannot further metabolize oxalate, it accumulates in the kidneys of PH1 patients, where it forms calcium oxalate crystals that cause severe kidney damage^34^. We therefore investigated whether peroxisomal RELOTACs could intercept mutant AGT during intracellular trafficking and restore its localization and corresponding function in peroxisomes.

**Figure 4.**
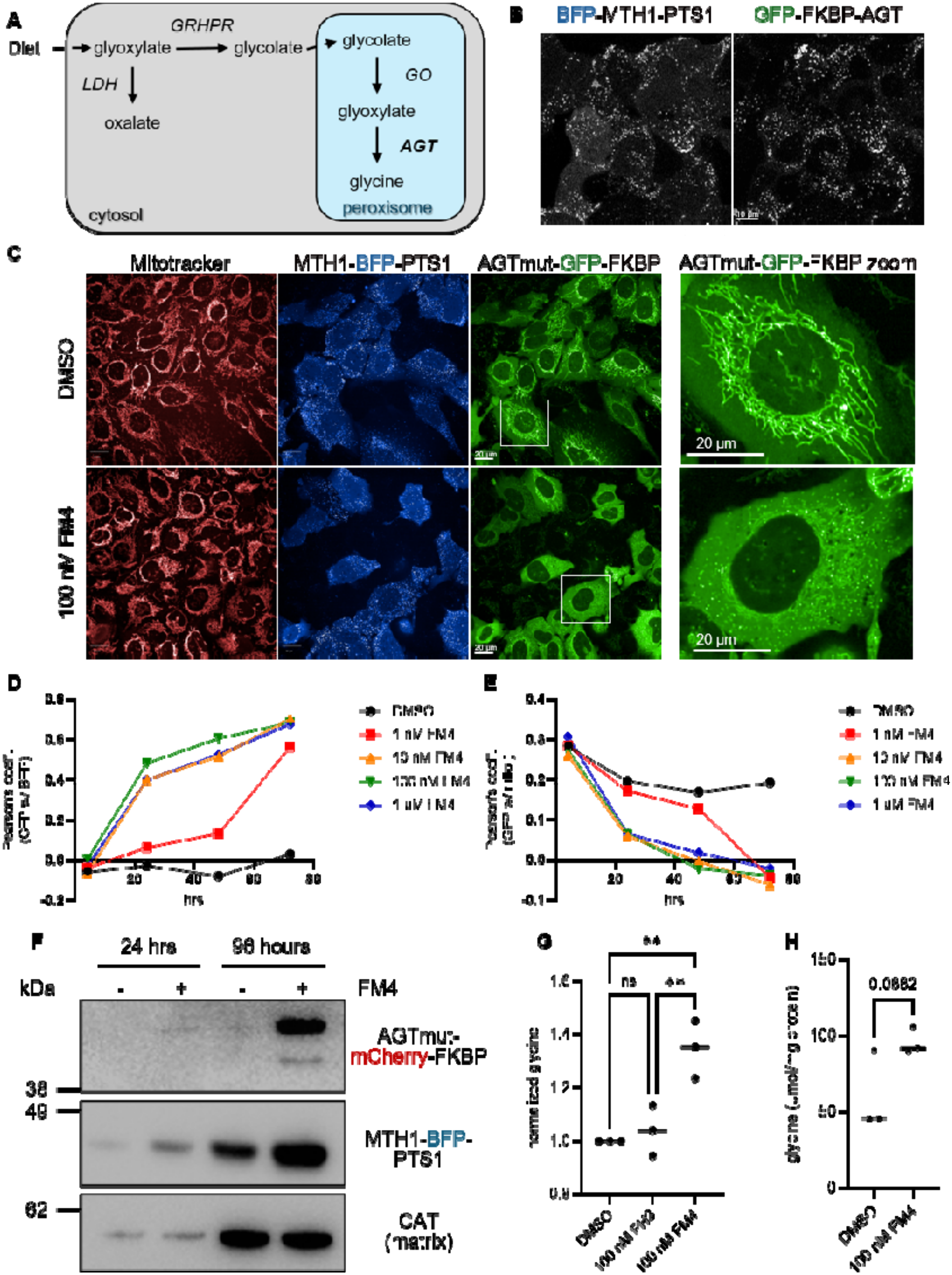
Peroxisomal RELOTACs can relocalize mutant AGT to increase glycine levels. **A)** Simplified schematic illustrating the metabolism of glyoxylate in human cells. **B)** Representative image of stable U2OS cells expressing GFP-FKBP-AGT and MTH1-BFP-PTS. **C)** Representative images of stable U2OS cells expressing AGTmut-GFP-FKBP and BFP-MTH1-PTS after 24 hours of DMSO (top row) or FM4 (bottom row) treatment. Left column: Mitotracker channel. Center-left column: BFP channel. Center-right column: GFP channel. Right column: zoomed in image of GFP channel. **D,E)** Pearson’s correlation coefficient of GFP signal with BFP signal **(D)** and of the GFP signal with the Mitotracker staining **(E)** of the cells in **C** treated with various concentrations of FM4 for 4, 24, 48, and 72 hours. Each dot represents the quantification from one image. See Figure S17 for corresponding images. **F)** Immunoblot upon making stable HEK293T cells containing HA-tagged Pex26, AGTmutant-mCherry-FKBP, and MTH1-BFP-PTS1 construct followed by treating with DMSO or 100 nM FM4 and then conducting the PEROXO-IP workflow. **G)** Quantification of glycine levels using a commercially available kit after 24 hours of treatment with DMSO control, FH3 control, or FM4, with excess glyoxylate added to the cultures. Each dot represents a biological replicate, which is an average of four technical replicates, and line indicates median. Significance calculated via one-way ANOVA, ∗∗ = p ≤ 0.01. **H)** Quantification of glycine levels from outsourced targeted metabolomics after 24 hours of treatment with DMSO control or FM4, with excess glyoxalate added to the cultures. Each dot represents a biological replicate, and line indicates median. Significance calculated via unpaired t-test with p value shown on graph.

To establish this model, we first confirmed that GFP-FKBP-tagged wild-type AGT localized to peroxisomes, whereas the disease-associated mutant AGT(P11L,G170R,I340M) primarily localized to mitochondria (Figure 4B, C; Figure S14B, C). Following FM4 treatment, mutant AGT progressively redistributed from mitochondria to peroxisomes, with a marked increase in co-localization with BFP-MTH1-PTS evident after twenty-four hours (Figure 4C; Figure S15, S16). Time course imaging further revealed continued accumulation of mutant AGT within peroxisomes over 72 hours, accompanied by a corresponding reduction in mitochondrial localization (Figure 4D, E; Figure S17). These experiments show increased peroxisomal localization and reduced mitochondrial colocalization of mutant AGT after FM4 treatment: they do not establish that RELOTACs extract AGT that has already entered mitochondria. One possible explanation is that FM4 captures newly synthesized AGT in the cytosol and redirects it to peroxisomes before mitochondrial import, which is consistent with the longer incubations required to observed reduced AGT colocalization with mitochondria, likely correlating with mitochondrial turnover. Additionally, PEX5 is not known to localize to mitochondria, making RELOTAC-mediated mitochondria to peroxisome transport unlikely. Biochemical peroxisomal isolation and immunoblotting further supported relocalization of mutant AGT to peroxisomes upon FM4 treatment (Figure 4F). These findings demonstrate that chemically induced proximity can redirect a disease-associated mislocalized protein to its native subcellular compartment.

We next asked whether restoration of peroxisomal localization translated into functional rescue. Since peroxisomal localized AGT produces glycine, we quantified cellular glycine production by a fluorescence-based commercial assay twenty-four hours after treatment with DMSO, FH3 (an additional control compound that binds to FKBP but not MTH1), or FM4 (Figure S16D). RELOTAC-mediated relocalization increased intracellular glycine levels relative to both control treatments upon supplementation with exogenous glyoxylate, the substrate for AGT (Figure 4G). Semi-quantitative metabolomics further supported increased glycine production after glyoxylate supplementation (Figure 4H). Together, these findings demonstrate that compartment-specific protein relocalization not only restores the physiological localization of mutant AGT but also rescues its phenotypic function, providing proof-of-concept that RELOTACs can therapeutically correct diseases driven by protein mislocalization.

### Peroxisomal RELOTACs can rewire peroxisomal biology

We next asked whether compartment-specific protein relocalization could extend beyond correcting aberrant protein mislocalization to otherwise alter peroxisomal biology. One important property of peroxisomes is their ability to detoxify hydrogen peroxide, as they contain many oxidative metabolic processes^35–37^. They detoxify hydrogen peroxide primarily through catalase, whose abundance declines with aging and is associated with increased oxidative stress and peroxisomal dysfunction^38–40^. We thus explored the possibility of relocalizing a cytosolic peroxidase to the peroxisome to augment local peroxide detoxification.

Glutathione peroxidase 1 (GPX1) and GPX4 are cytosolic antioxidant enzymes that utilize glutathione to reduce hydrogen peroxide to water, though GPX4 prefers lipid-hydroperoxide substrates and also resides in the nucleus and mitochondria (Figure 5A)^41,42^. Because glutathione is also present within the peroxisomal lumen^43,44^, we reasoned that these enzymes should remain catalytically competent following relocalization. To test this hypothesis, we generated stable U2OS cells expressing GFP-FKBP-GPX1 or -GPX4 together with BFP-MTH1-PTS (Figure S18A). FM4 treatment efficiently redirected GFP-FKBP-GPX1 or -GPX4 from the cytosol to peroxisomes, as confirmed by fluorescence microscopy (Figure 5B ,C; Figure S18, S19).

**Figure 5.**
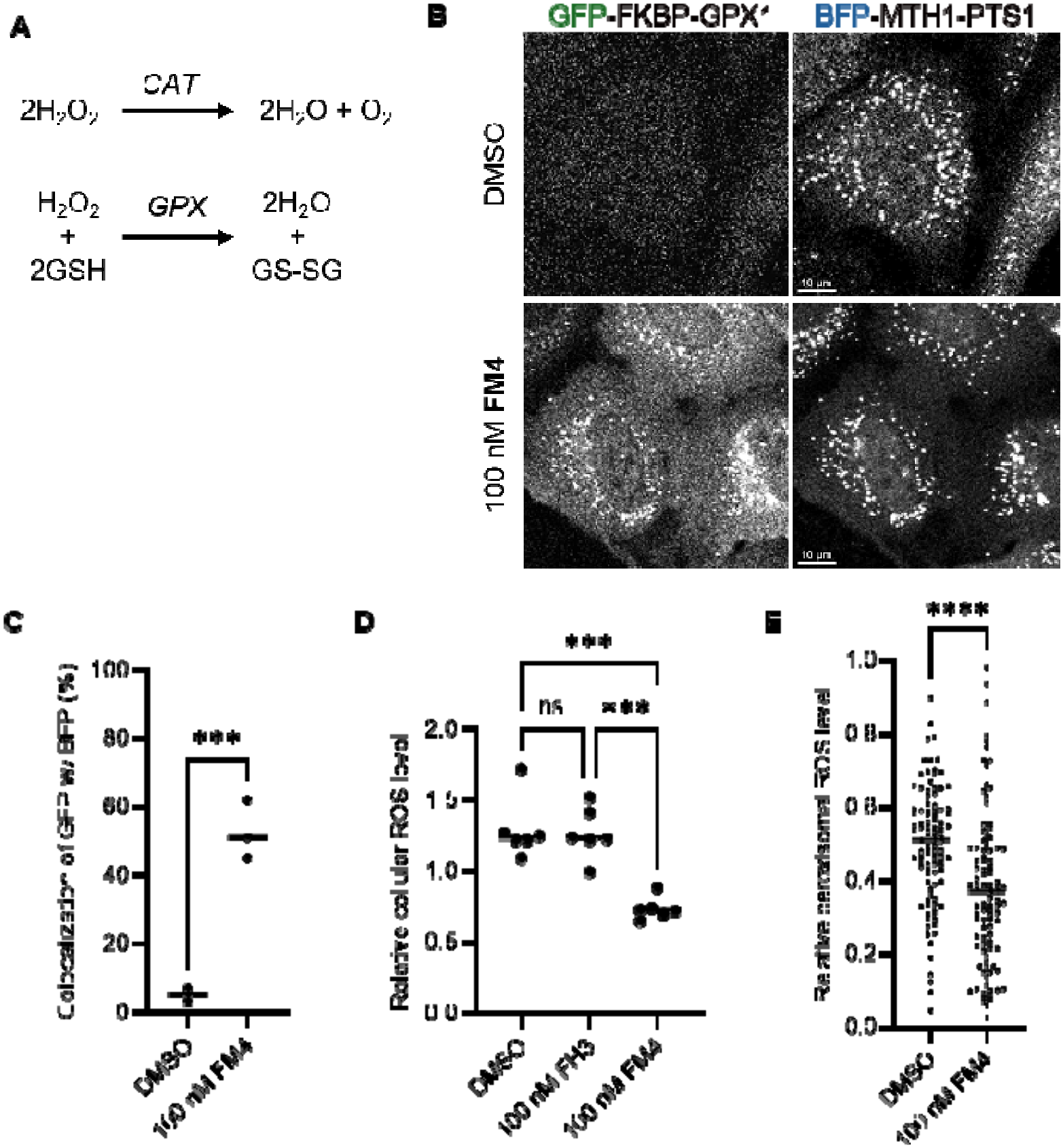
Peroxisomal RELOTACs can relocalize cytosolic peroxidases to decrease ROS levels. **A)** Schematic of the enzymatic reactions of catalase (CAT) and glutathione peroxidases (GPX). GSH: glutathione monomer. GS-SG: glutathione thiol-linked dimer. **B)** Representative images of stable U2OS cells expressing GFP-FKBP-GPX1 and BFP-MTH1-PTS after 24 hours of DMSO (top row) or FM4 (bottom row) treatment. Left column: GFP channel. Right column: BFP channel. **C)** Quantification of the percentage of GFP signal colocalized with BFP of the cells in **B**. Each dot represents the quantification from one image, and line indicates median. Significance calculated via unpaired t-test, ∗∗∗ = p ≤ 0.001. **D)** Relative cellular ROS levels based on normalized fluorescence from a hydrogen peroxide sensor with cells from **B** treated 24 hours with 115 nM sodium selenite and DMSO control, FH3 control, or FM4. Each dot represents a biological replicate, and line indicates median. Significance calculated via one-way ANOVA, ns = not significant, ∗∗∗ = p ≤ 0.001. **E)** Relative peroxisomal ROS levels of 100 peroxisomes based on the F488/F402 ratio produced by the Hyper7-PTS1 biosensor in cells from Figure S21B treated 24 hours with 115 nM sodium selenite, 5 mM CAT inhibitor, and DMSO control or FM4. Each dot represents the quantification of signal from one peroxisome, and line indicates median. Significance calculated via unpaired t-test, ∗∗∗∗ = p ≤ 0.0001.

We next determined whether relocalization translated into functional improvement of peroxisomal redox homeostasis. Cells were treated with DMSO, FH3, or FM4 for twenty-four hours before intracellular reactive oxygen species (ROS) were quantified using CellROX Deep Red. Only FM4 treatment significantly reduced cellular ROS levels (Figure 5D, Figure S20), indicating that relocalized GPX retained functional antioxidant activity within the peroxisomal environment. Peroxisome-specific ROS was further evaluated under conditions of catalase inhibition using a genetically encoded peroxisomal ROS biosensor and confirmed that FM4 treatment significantly reduced peroxisomal ROS levels in comparison to DMSO treated control (Figure 5E, Figure S21, S22)^45–47^.

Intriguingly, relocalization of GPX1 to peroxisomes did not alter the relative abundance of its substrate monomer glutathione, as experiments with a genetically encoded peroxisomal glutathione biosensor saw the ratio of monomer to dimerized glutathione (GSH:GSSG) to be unchanged, while an increase in the ratio of GSH to GSSG was even observed in the case of GPX4 relocalization (Figure S23)^43,46^. Though one might have postulated that relocalizing GPX1 or GPX4 to peroxisomes could deplete the peroxisome’s supply of GSH, the above results suggest that is not the case. At present, it is difficult to provide a straightforward answer regarding the cause in the rise of the GSH:GSSG ratio under GPX4 relocalization. Interestingly, in a previous study, transgenic mice overexpressing GPX4 likewise saw an increase in the GSH:GSSG ratio in the skeletal muscle tissue collected, though that study posits no corresponding explanation^48^. We suspect it could be due to secondary protective effects, though further investigation is warranted.

Together, these findings demonstrate that RELOTACs can restore compartment-specific function by importing novel cytosolic proteins. Beyond correcting protein mislocalization, compartment-specific protein relocalization therefore enables rewiring of biological systems through recruitment of endogenous proteins, substantially expanding the therapeutic scope of induced proximity.

## DISCUSSION

Chemically induced proximity has rapidly evolved from a strategy for targeted protein degradation into a broader platform for controlling protein function. Here, we extend this paradigm by establishing peroxisomal protein relocalization as a new therapeutic capability of induced proximity. Rather than altering protein abundance or post-translational state, RELOTACs enable programmable control over where proteins reside within the cell, thereby expanding event-driven pharmacology to include spatial regulation of protein function. Importantly, we demonstrate that peroxisomal relocalization is not only achievable but also produces meaningful biological outcomes, establishing protein localization itself as a therapeutically tractable endpoint.

Beyond demonstrating proof-of-concept for peroxisomal RELOTACs, our studies define several general design principles for peroxisomal protein relocalization. First, different CIP systems and modalities (i.e. heterobifunctional small molecule versus molecular glue) can be used to transport proteins into peroxisomes. Furthermore, piggybacking on endogenous peroxisomal proteins, such as EHHADH and ACOX1, can be used to achieve relocalization. Indeed, identifying suitable peroxisomal piggyback partners could prove essential if future efforts to find a non-inhibitory PEX5 ligand fall short.

Our findings further illustrate that peroxisomal protein relocalization enables multiple therapeutic mechanisms. We first demonstrate correction of disease-associated protein mislocalization by restoring mutant AGT to the peroxisome, resulting in recovery of enzymatic function in cells. We also extend the concept beyond correction of protein trafficking defects by demonstrating alteration of organelle environment through redirecting a protein to a non-native compartment. This capability substantially expands the therapeutic landscape of induced proximity, suggesting that compartment-specific protein relocalization may not only repair defective trafficking but also reprogram cellular function by creating new intracellular protein activities.

An important implication of these findings is that RELOTACs need not be restricted to diseases caused by protein mislocalization. Any biological process in which protein function depends on subcellular localization may, in principle, become amenable to pharmacological intervention through compartment-specific relocalization that drives gain- or loss-of-function. Potential applications include selective modulation of signaling pathways, restoration of organelle-specific enzymatic activities, rewiring of metabolic pathways, and engineering synthetic cellular functions. As additional transport pathways become chemically accessible, compartment-specific protein relocalization may evolve into a general strategy for controlling intracellular protein geography in much the same way that targeted protein degradation has transformed control of protein abundance.

Several challenges remain before RELOTACs can be broadly translated. Much of the current work relies on genetically encoded model systems, reflecting the limited availability of silent ligands for both target proteins and intracellular transport machinery. Expanding ligand discovery, particularly for endogenous transport receptors that preserve native trafficking function, will therefore be an important priority. Equally important will be determining how direct engagement of intracellular transport machinery influences endogenous trafficking networks and defining the extent to which transport receptors can be recruited without perturbing physiological transport of native cargo proteins. Addressing these questions will establish the mechanistic framework needed for next-generation compartment-specific relocalization therapeutics.

Collectively, our findings establish peroxisomal protein relocalization as a potential therapeutic strategy within the expanding induced proximity landscape. By providing both a conceptual framework and practical design principles for engineering programmable peroxisomal trafficking, this work broadens the therapeutic scope of induced proximity beyond degradation and post-translational modification toward precise spatial control of protein function and biology.

## RESOURCE AVAILABILITY

### Lead contact

Further information and requests for resources and reagents should be directed to and will be fulfilled by the lead contact, Patrick Ryan Potts

### Materials availability

Materials generated in this study are available upon request and completion of an MTA.

### Data and code availability

• All data reported in this paper will be shared by the lead contact upon request.

• This paper does not report original code.

• Any additional information required to analyze the data reported in this paper is available from the lead contact upon request.

## ACKNOWLEDGEMENTS

We thank Jiansong Xie for his assistance in microscopy training and Asha Kelley and Andres Lopez for their assistance with flow cytometry sorting. We thank all members of the Induced Proximity Platforms and Amgen Postdoctoral Fellows groups for helpful discussions.

## AUTHOR CONTRIBUTIONS

V.C.X., S.K., and P.R.P. conceptualized the project and designed experiments. V.C.X. performed experiments and analyzed data. V.C.X. wrote the original draft, which S.K. and P.R.P. revised. F.D.S.M., S.K., and P.R.P. supervised the project.

## SUPPLEMENTARY INFORMATION

Document S1 contains Figures S1–S23.

