## Supplemental Information for "Peroxisomal RELOTACs use chemically induced proximity to redirect protein localization and rewire cellular function"

^*^ Corresponding authors: [skoira01@amgen.com](mailto:skoira01@amgen.com), [ryan.potts@amgen.com](mailto:ryan.potts@amgen.com)

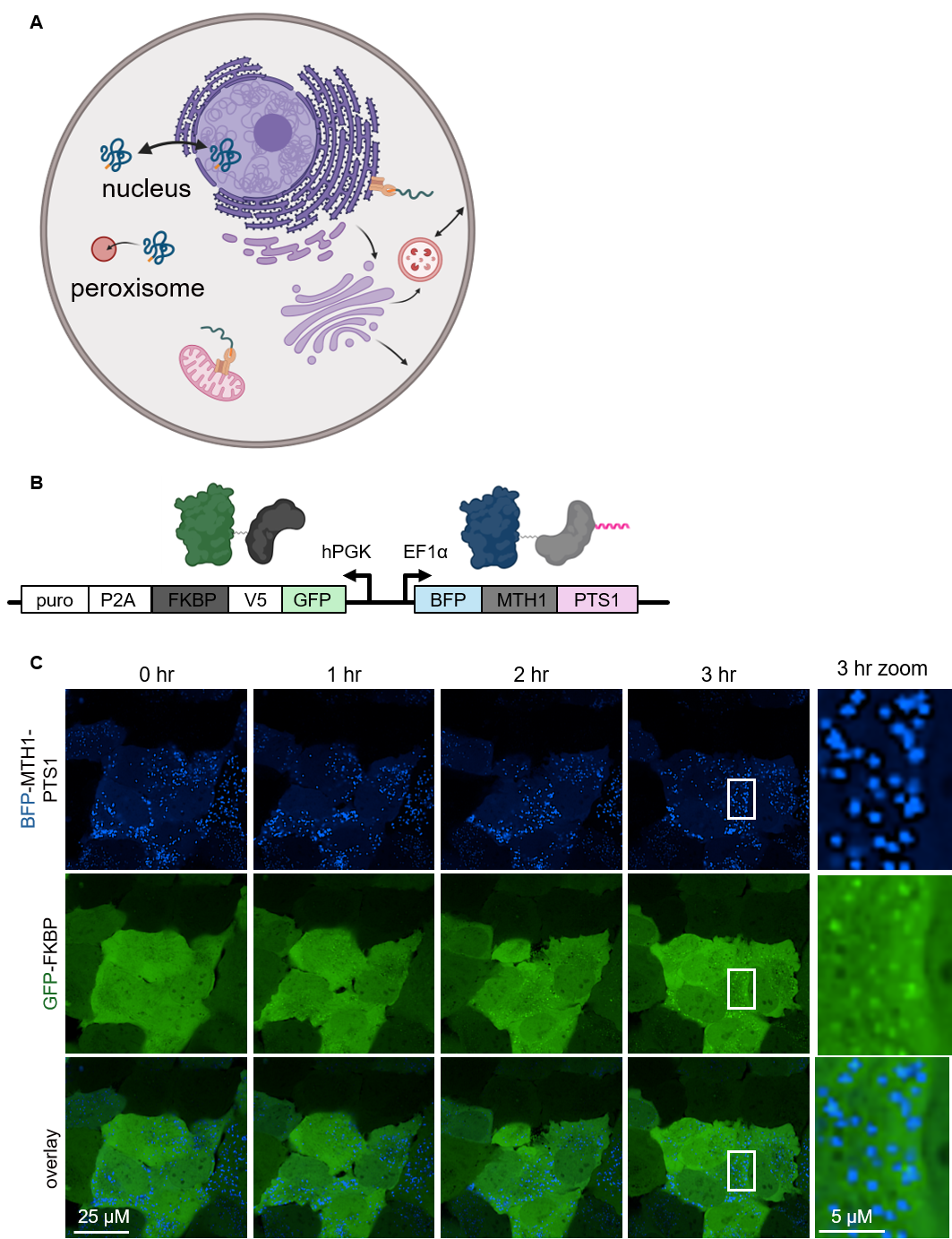

**Figure S1. Chemically induced proximity can transport proteins from the cytosol to peroxisomes, related to Figure 1.**

**A)** Diagram illustrating which organelles can import fully folded proteins. **B)** Plasmid map of the RELOTAC construct integrated into the stable cells used in Figures 1D-G and 2A-C and Figures S1C, S2, S3, S7, and S8. **C)** Representative time course images of stable U2OS cells expressing GFP-FKBP and BFP-MTH1-PTS1 after treatment with 100 nM FM4. Top row: BFP channel. Middle row: GFP channel. Bottom row: overlay of GFP and BFP channels.

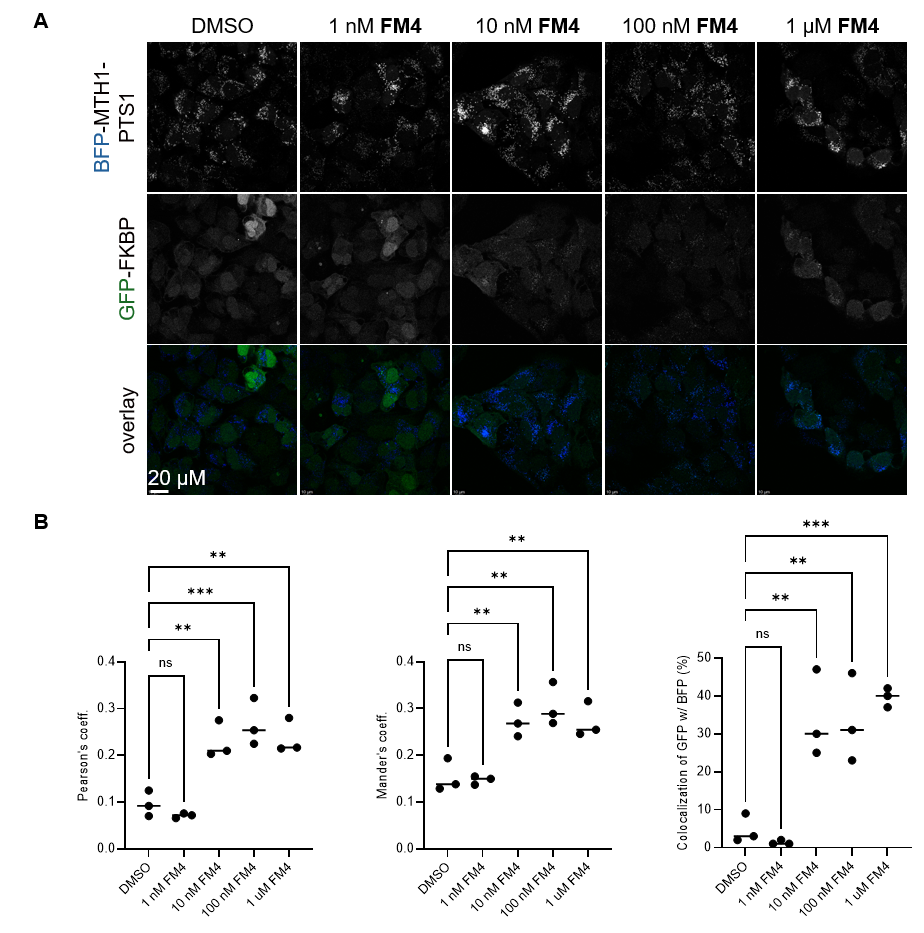

**Figure S2. Imaging of peroxisomal RELOTAC cells 4 hours after treatment with various FM4 concentrations, related to Figure 1.**

**A)** Representative images of stable U2OS cells expressing GFP-FKBP and BFP-MTH1-PTS1 after 4 hours of treatment with the indicated FM4 concentrations and subsequent fixation. Top row: BFP channel. Middle row: GFP channel. Bottom row: overlay of GFP and BFP channels. **B)** Quantification of colocalization of BFP and GFP signals using Pearson’s correlation coefficient as calculated using Huygens software (left column), Mander’s coefficient as calculated using Huygens software (middle column), and percentage of GFP colocalized with BFP using Imaris software (right column). Each dot represents the quantification from one image, and line indicates median. Significance calculated via one-way ANOVA, ∗∗ = p ≤ 0.01, ∗∗∗ = p ≤ 0.001.

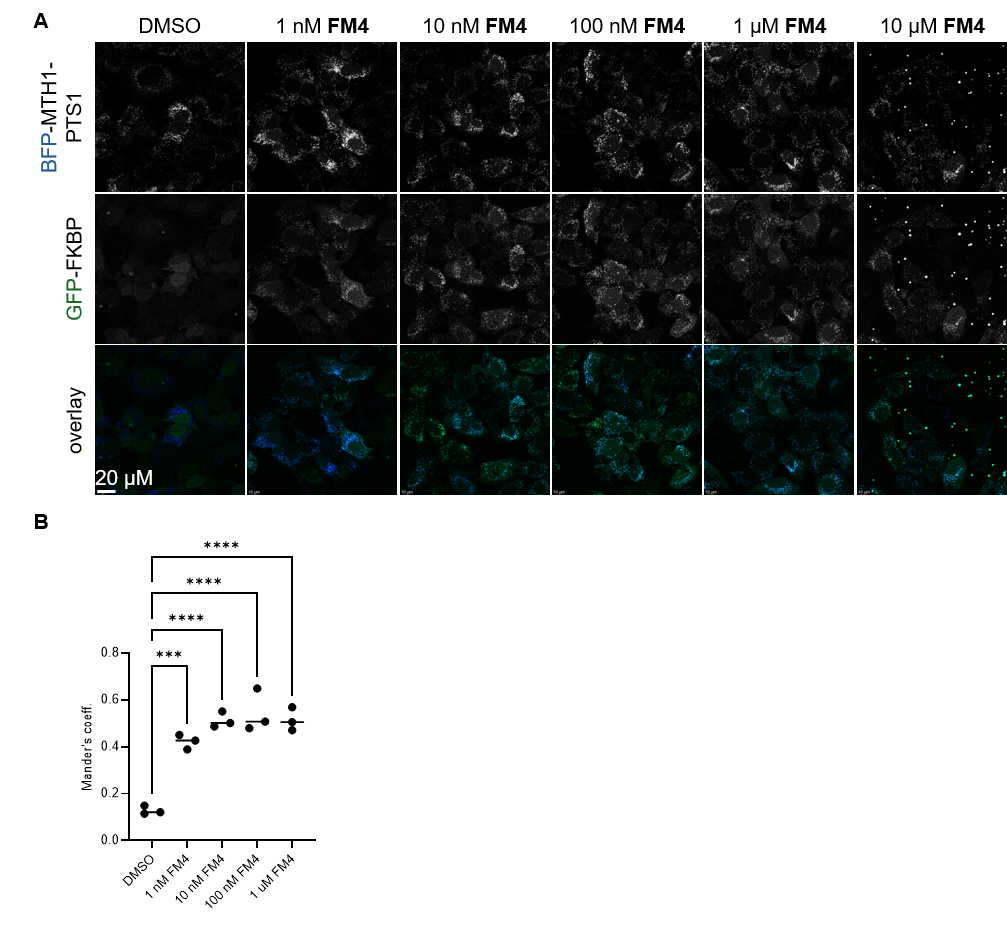

**Figure S3. Imaging of peroxisomal RELOTAC cells 24 hours after treatment with various FM4 concentrations, related to Figure 1.**

**A)** Representative images of stable U2OS cells expressing GFP-FKBP and BFP-MTH1-PTS1 after 24 hours treatment with the indicated FM4 concentrations and subsequent fixation. Miscellaneous GFP and BFP puncta at the 10 µM FM4 concentration suggests toxicity at this dose. Top row: BFP channel. Middle row: GFP channel. Bottom row: overlay of GFP and BFP channels. **B)** Quantification of colocalization of BFP and GFP signals using Mander’s coefficient as calculated using Huygens software. Each dot represents the quantification from one image, and line indicates median. Significance calculated via one-way ANOVA, ∗∗∗ = p ≤ 0.001, ∗∗∗∗ = p ≤ 0.0001.

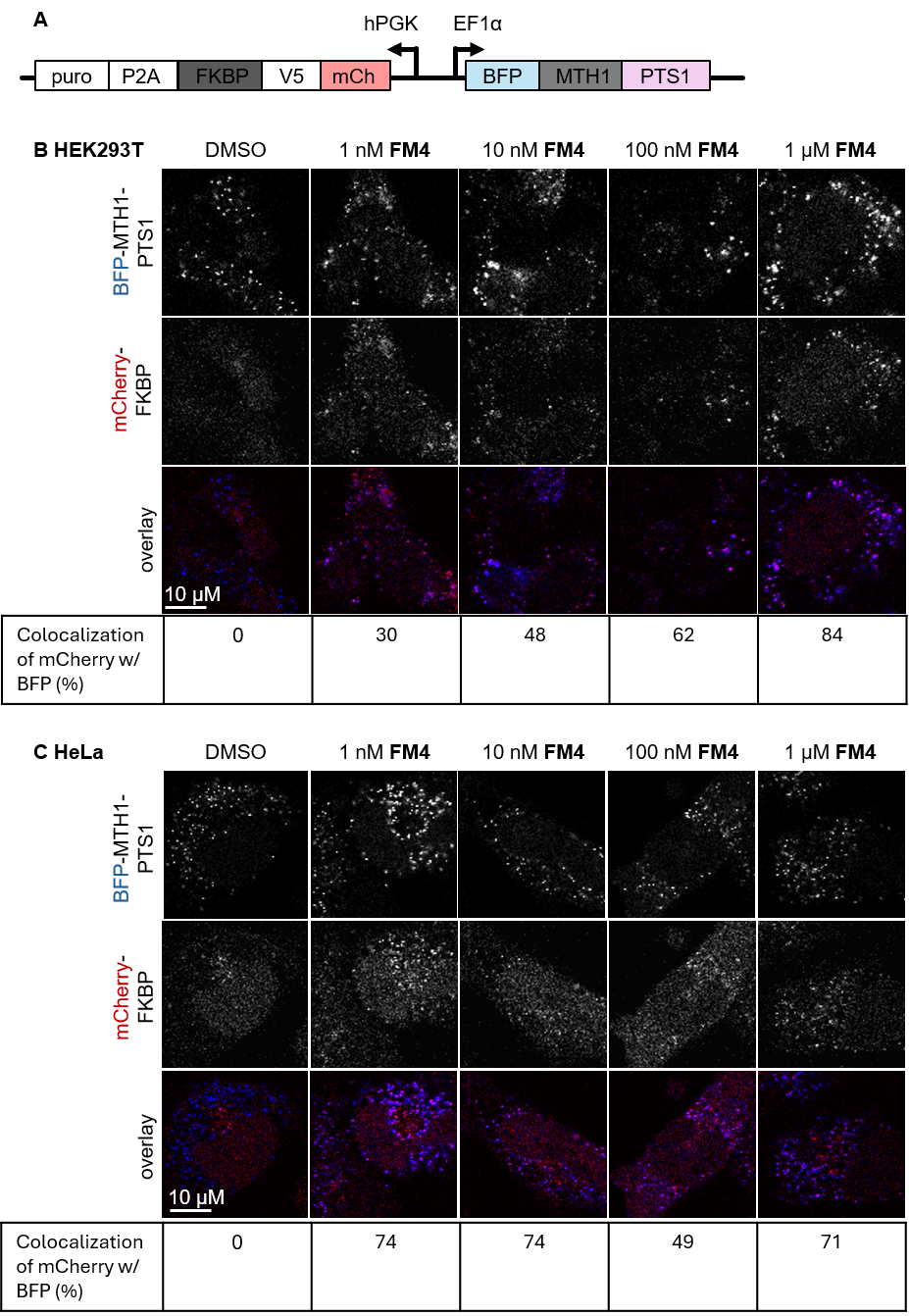

**Figure S4. Imaging of additional cell types with stably expressed peroxisomal RELOTAC constructs, related to Figure 1.**

**A)** Plasmid map of the RELOTAC construct integrated into the stable cells used in this figure, Figure 1H, and Figures S5 and S6. **B, C)** Representative images of stable HEK293T cells **(B)** and stable HeLa cells **(C)** expressing mCherry-FKBP and BFP-MTH1-PTS1 after 24 hours treatment with the indicated FM4 concentrations and subsequent fixation. Top row: BFP channel. Middle row: mCherry channel. Bottom row: overlay of mCherry and BFP channels. Bottom table: Percentage of mCherry colocalized with BFP for each image above as calculated using Imaris software.

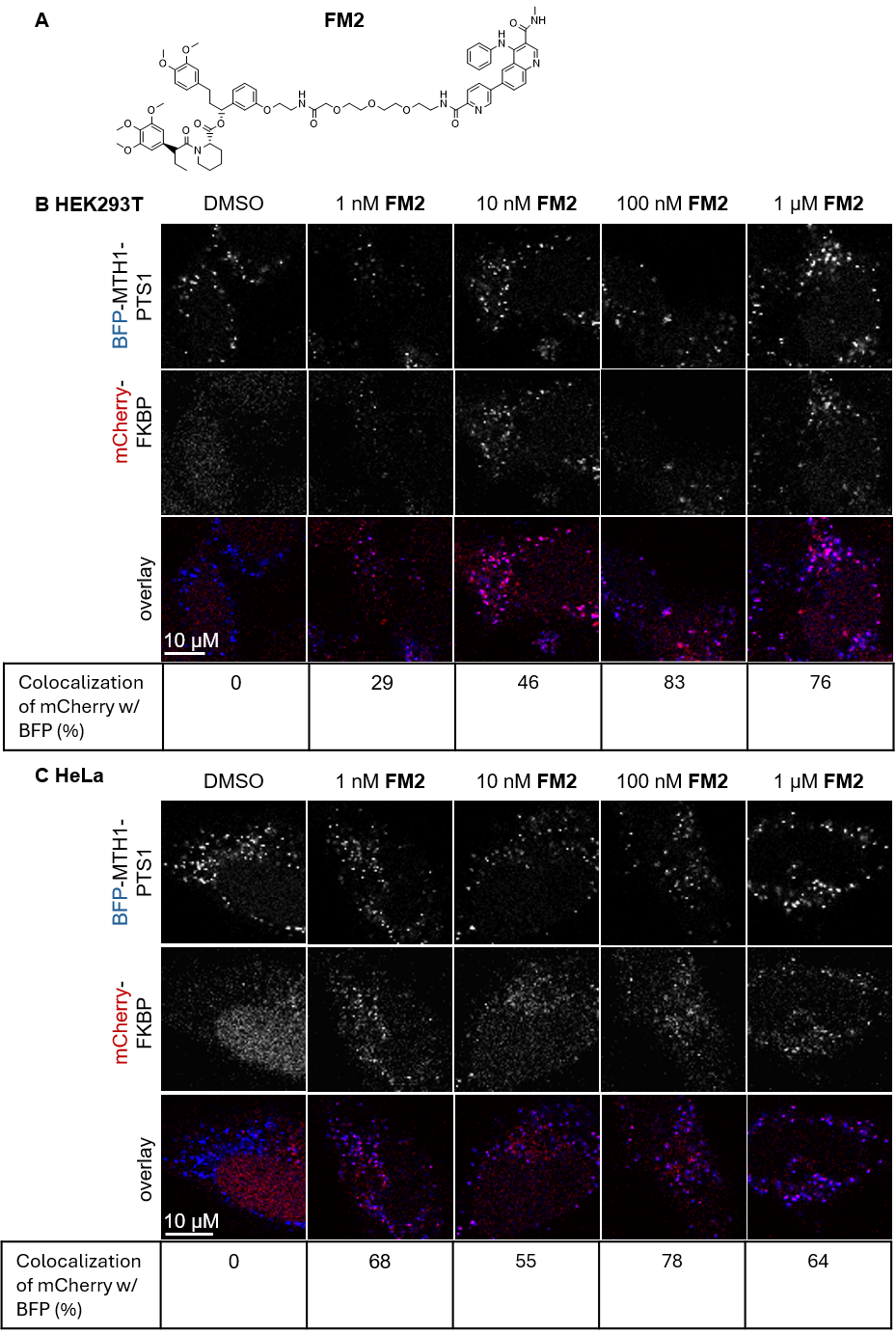

**Figure S5. Imaging using FM2 with stably expressed peroxisomal RELOTAC constructs, related to Figure 1.**

**A)** Structure of FM2. **B,C)** Representative images of stable HEK293T cells **(B)** and stable HeLa cells **(C)** expressing mCherry-FKBP and BFP-MTH1-PTS1 after 24 hours treatment with the indicated FM2 concentrations and subsequent fixation. Top row: BFP channel. Middle row: mCherry channel. Bottom row: overlay of mCherry and BFP channels. Bottom table: Percentage of mCherry colocalized with BFP for each image above using Imaris software.

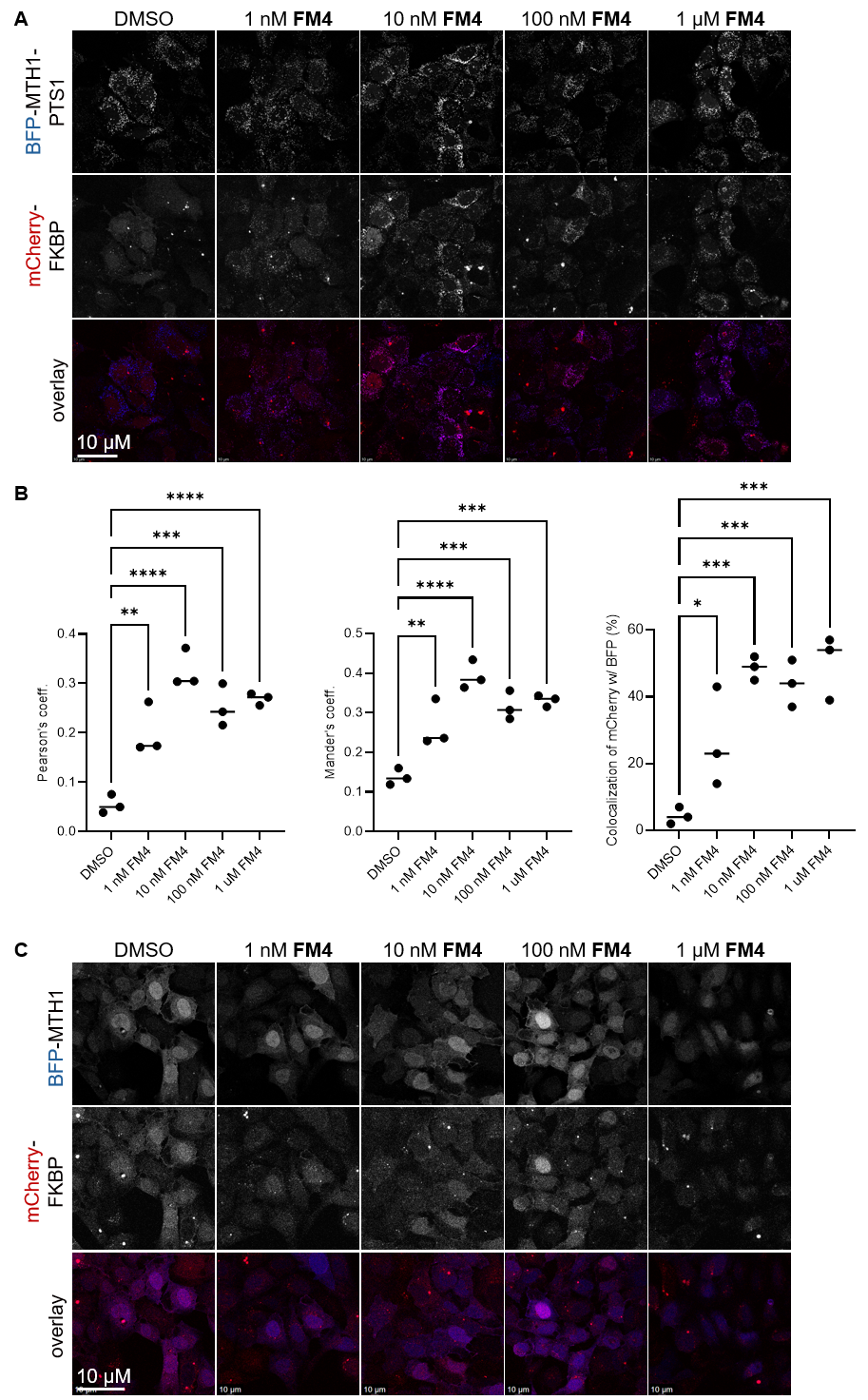

**Figure S6. Imaging stably expressed peroxisomal RELOTAC constructs with and without PTS1, related to Figure 1.**

**A)** Representative images of stable U2OS cells expressing mCherry-FKBP and BFP-MTH1-PTS1 after 24 hours treatment with the indicated FM4 concentrations and subsequent fixation. Top row: BFP channel. Middle row: mCherry channel. Bottom row: overlay of mCherry and BFP channels. **B)** Quantification of colocalization of BFP and mCherry signals using Pearson’s correlation coefficient as calculated using Huygens software (left column), Mander’s coefficient as calculated using Huygens software (middle column), and percentage of mCherry colocalized with BFP using Imaris software (right column). Each dot represents the quantification from one image, and line indicates median. Significance calculated via one-way ANOVA, ∗∗ = p ≤ 0.01, ∗∗∗ = p ≤ 0.001, ∗∗∗∗ = p ≤ 0.0001. **C)** Representative images of stable U2OS cells expressing mCherry-FKBP and BFP-MTH1 after 24 hours treatment with the indicated FM4 concentrations and subsequent fixation. Top row: BFP channel. Middle row: mCherry channel. Bottom row: overlay of mCherry and BFP channels.

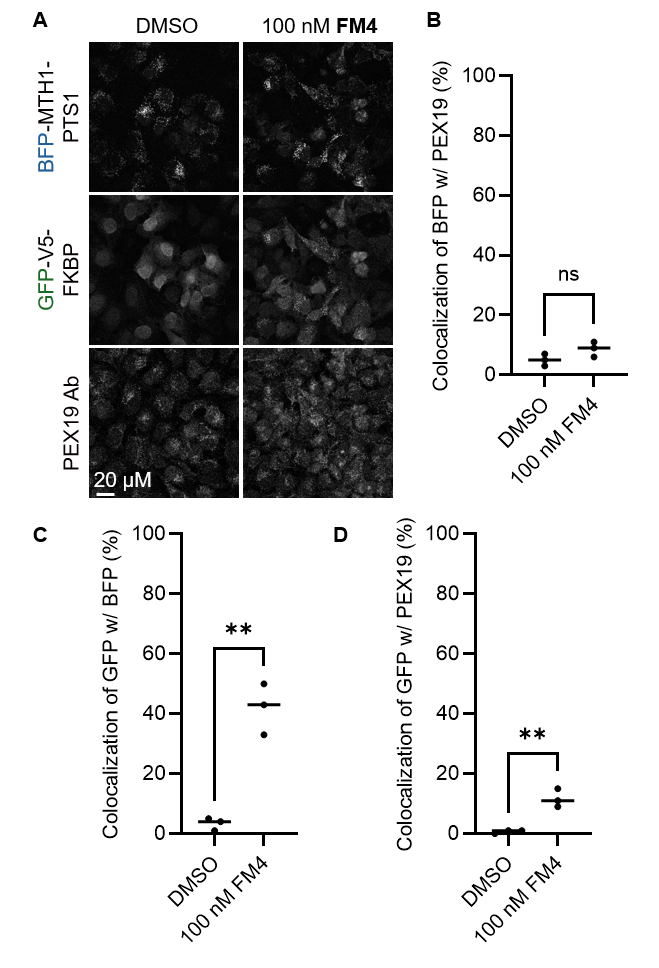

**Figure S7. Immunofluorescence imaging of peroxisomal RELOTAC with the PEX19 peroxisomal membrane protein antibody marker, related to Figure 2.**

**A)** Representative images of stable U2OS cells expressing GFP-FKBP and BFP-MTH1-PTS1 after 24 hours of treatment with DMSO or 100 nM FM4 and subsequent fixation and staining with anti-mouse V5 and anti-rabbit PEX19 antibodies in an immunofluorescence workflow (used Alexa 488 conjugated mouse and Alexa 594 conjugated rabbit secondary antibodies). Top row: BFP channel. Middle row: 488 channel. Bottom row: 594 channel. **B, C, D)** Percentage of BFP colocalized with PEX19 peroxisomal antibody marker **(B)**, 488 channel colocalized with BFP channel **(C)**, and 488 channel colocalized with PEX19 peroxisomal antibody marker **(D)** as calculated using Imaris software. Each dot represents the quantification from one image, and line indicates median. Significance calculated via unpaired t-test, ns = not significant, ∗ = p ≤ 0.05, ∗∗ = p ≤ 0.01, ∗∗∗∗ = p ≤ 0.0001.

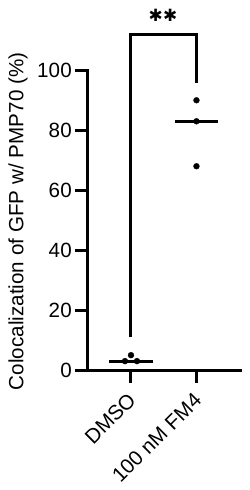

**Figure S8. Quantification of the percentage of GFP-V5-FKBP colocalized with the PMP70 signal in DMSO versus FM4 conditions without additional treatment prior to fixation, related to Figure 2.**

Each dot represents the quantification from one image, and line indicates median. Significance calculated via unpaired t test, ∗∗ = p ≤ 0.01.

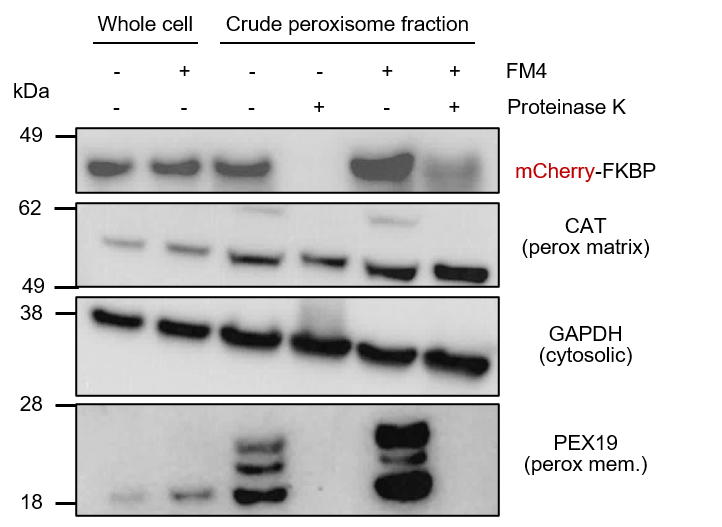

**Figure S9. Immunoblot from the biochemical protease protection assay, related to Figure 2.**

Stable HEK293T cells containing HA-tagged Pex26 and the peroxisomal RELOTAC construct illustrated in Figure S4A were treated with DMSO or 100 nM FM4 followed by lysis and centrifugation to crudely isolated peroxisomes and then treated with or without proteinase K to digest non-membrane encapsulated proteins

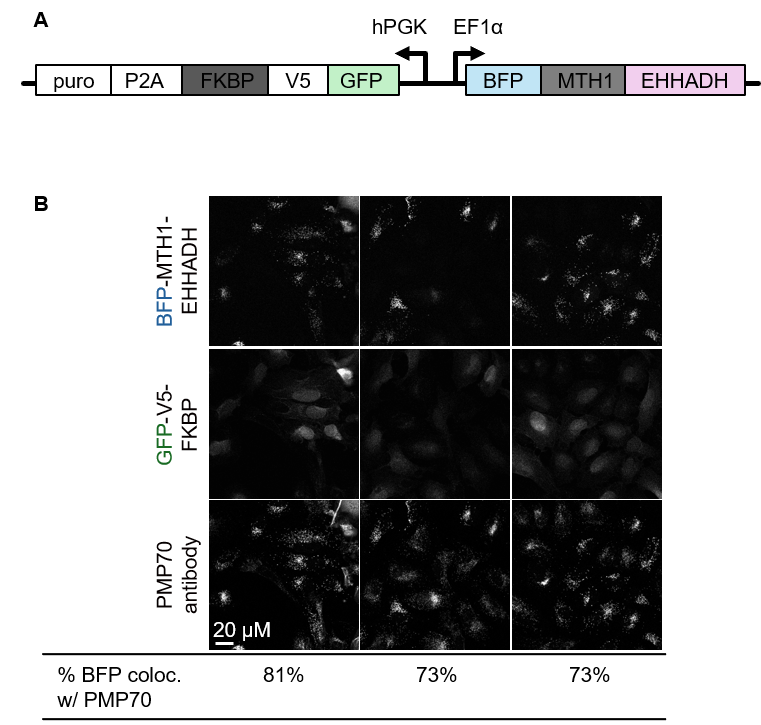

**Figure S10. Immunofluorescence to confirm EHHADH peroxisomal localization, related to Figure 3.**

**A)** Plasmid map of the EHHADH RELOTAC construct integrated into stable cells. **B)** Representative immunofluorescence images of EHHADH peroxisomal RELOTAC construct-containing stable U2OS cells. Top row: BFP channel. Middle row: 488 channel, which reads out a mouse V5 antibody plus anti-mouse 488 secondary antibody. Bottom row: 594 channel, which reads out a rabbit PMP70 antibody plus anti-rabbit 594 secondary antibody. Bottom table: Percentage of BFP colocalized with the PMP70 antibody for each image above calculated using Imaris software.

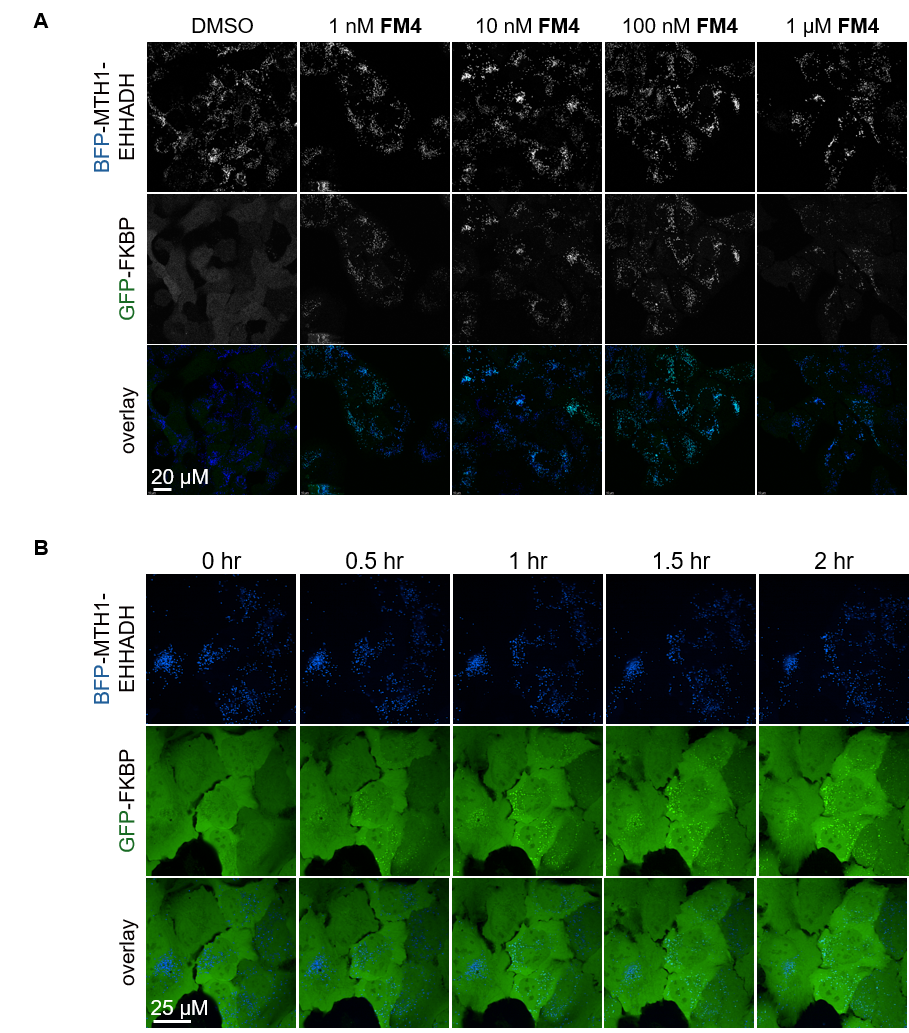

**Figure S11. Imaging of EHHADH-driven peroxisomal RELOTAC cells, related to Figure 3.**

**A)** Representative live cell images of EHHADH peroxisomal RELOTAC stable U2OS cells after 24 hours treatment with the indicated FM4 concentrations. Top row: BFP channel. Middle row: GFP channel. Bottom row: overlay of GFP and BFP channels. **B)** Time course imaging of EHHADH peroxisomal RELOTAC stable U2OS cells upon treatment with 100 nM FM4. Top row: BFP channel. Middle row: GFP channel. Bottom row: overlay of GFP and BFP channels.

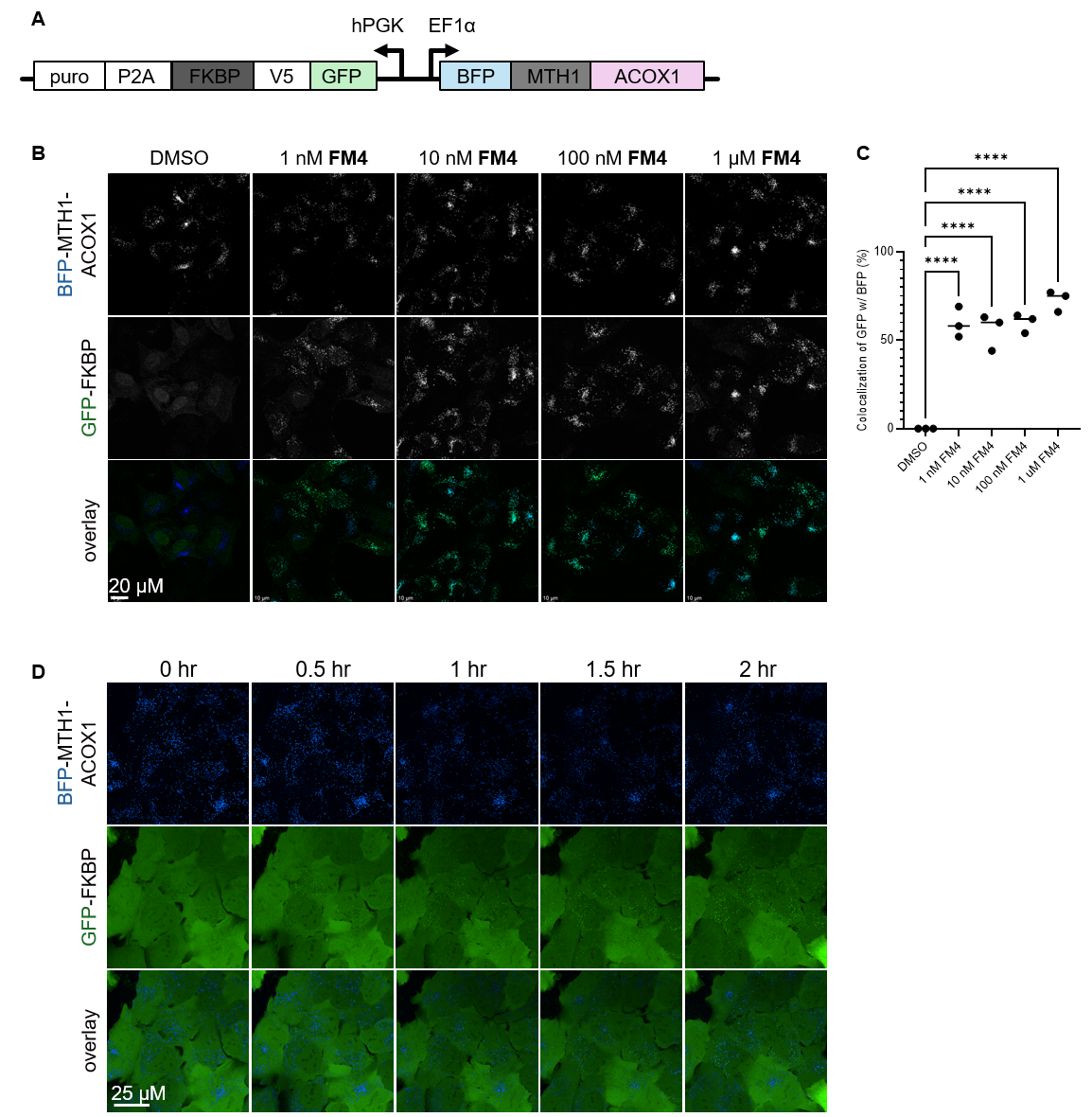

**Figure S12. Imaging of ACOX1-driven peroxisomal RELOTAC cells, related to Figure 3.**

**A)** Plasmid map of the ACOX1 RELOTAC construct integrated into stable cells. **B)** Representative images of ACOX1 peroxisomal RELOTAC stable U2OS cells after 24 hours treatment with the indicated FM4 concentrations and subsequent fixation. Top row: BFP channel. Middle row: GFP channel. Bottom row: overlay of GFP and BFP channels. **C)** Quantification of the percentage of GFP colocalized with BFP in of the cells in **B**. Each dot represents the quantification from one image, and line indicates median. Significance calculated via one-way ANOVA, ∗∗∗∗ = p ≤ 0.0001. **D)** Time course imaging of stable U2OS cells expressing the ACOX1 RELOTAC construct after treatment with 100 nM FM4. Top row: BFP channel. Middle row: GFP channel. Bottom row: overlay of GFP and BFP channels.

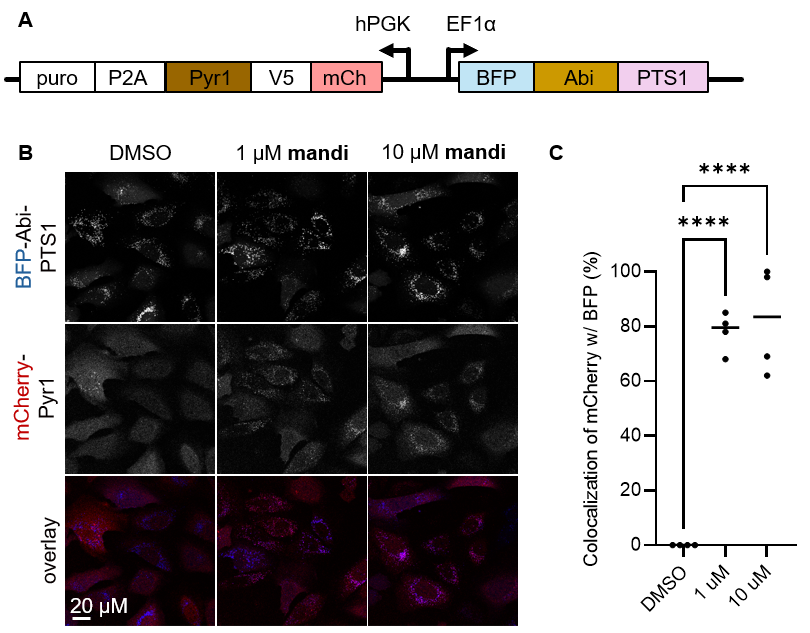

**Figure S13. Imaging of peroxisomal RELOTACs induced by an alternative dimerization pair, related to Figure 3.**

**A)** Plasmid map of RELOTAC construct integrated into stable cells used in this figure and in Figure 3G. **B)** Representative live cell images of stable U2OS cells expressing mCherry-Pyr1 and BFP-Abi-PTS1 upon treatment with various concentrations of mandipropamid for 4 hours. Top row: BFP channel. Middle row: mCherry channel. Bottom row: overlay of mCherry and BFP channels. C**)** Percentage of mCherry colocalized with BFP calculated using Imaris software. Each dot represents the quantification from one image, and line indicates median. Significance calculated via one-way ANOVA, ∗∗∗∗ = p ≤ 0.0001.

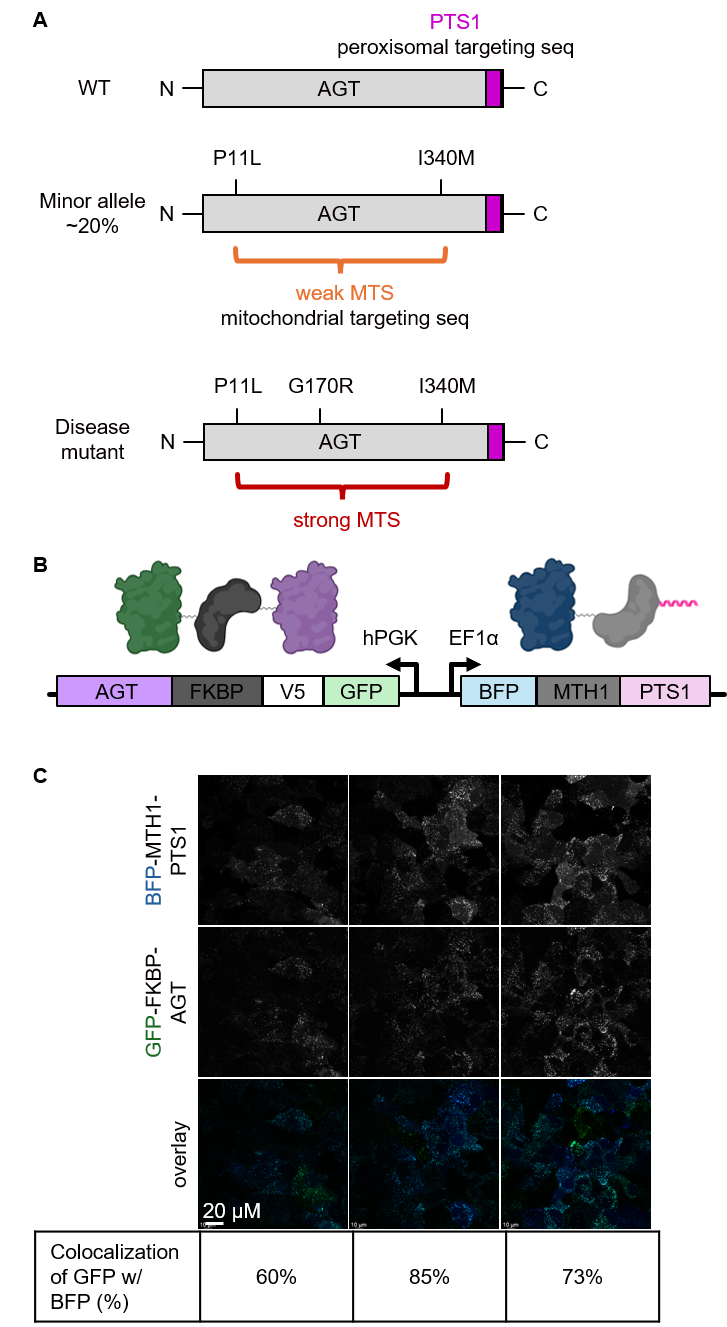

**Figure S14. Imaging wild-type AGT to confirm native peroxisomal localization, related to Figure 4.**

**A)** Schematics illustrating wild-type AGT, a prevalent minor allele, and the PH1 associated-disease mutant assessed in this work. **B)** Plasmid map of the GFP-tagged AGT construct integrated into stable cells used in this figure and in Figure 4B. **C)** Representative live cell images of stable U2OS cells expressing GFP-FKBP-AGT and BFP-MTH1-PTS1. Top row: BFP channel. Middle row: GFP channel. Bottom row: overlay of GFP and BFP channels. Bottom table: Percentage of GFP colocalized with BFP in the above image calculated using Imaris software.

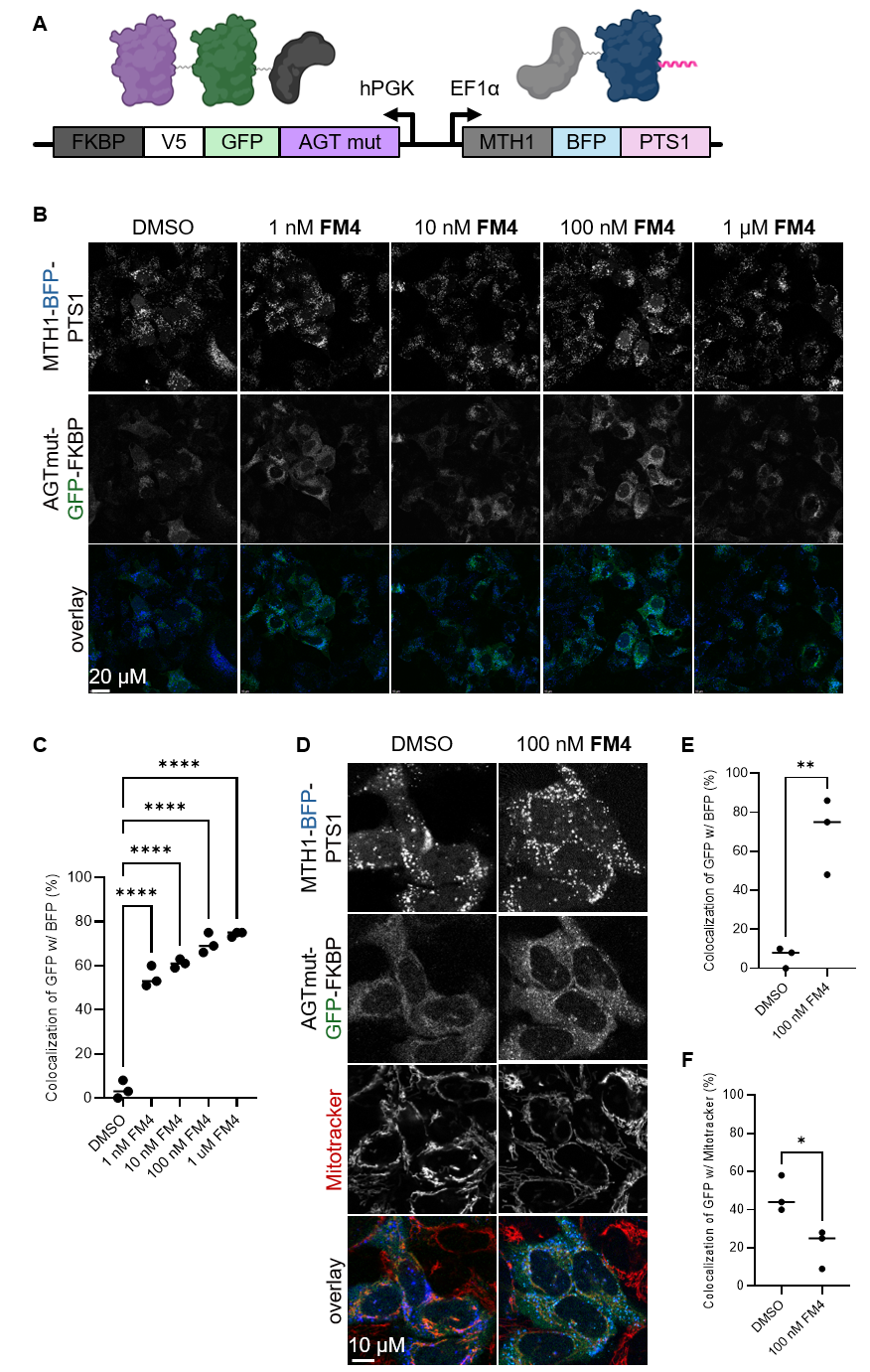

**Figure S15. Peroxisomal RELOTACs can relocalize mutant AGT to peroxisomes, related to Figure 4.**

**A)** Plasmid map of the GFP-tagged AGT mutant construct integrated into stable cells. **B)** Representative images of fixed stable U2OS cells expressing AGTmutant-GFP-FKBP and MTH1-BFP-PTS1 upon 24 hours of treatment with various FM4 concentrations. Top row: BFP channel. Middle row: GFP channel. Bottom row: overlay of GFP and BFP channels. **C)** Percentage of GFP colocalized with BFP calculated using Imaris software. Each dot represents the quantification from one image, and line indicates median. Significance calculated via one-way ANOVA, ∗∗∗∗ = p ≤ 0.0001. **D)** Representative images of fixed stable U2OS cells expressing AGTmutant-GFP-FKBP and MTH1-BFP-PTS1 upon 24 hours of treatment with DMSO or 100 nM FM4 followed by staining for immunofluorescence. Top row: BFP channel. Top middle row: GFP channel. Bottom middle row: Mitotracker channel. Bottom row: overlay of GFP, BFP, and Mitotracker channels. **E,F)** Percentage of GFP colocalized with BFP **(E)** and percentage of GFP colocalized with Mitotracker **(F)** calculated using Imaris software. Each dot represents the quantification from one image, and line indicates median. Significance calculated via unpaired t-test, ∗ = p ≤ 0.05, ∗∗ = p ≤ 0.01.

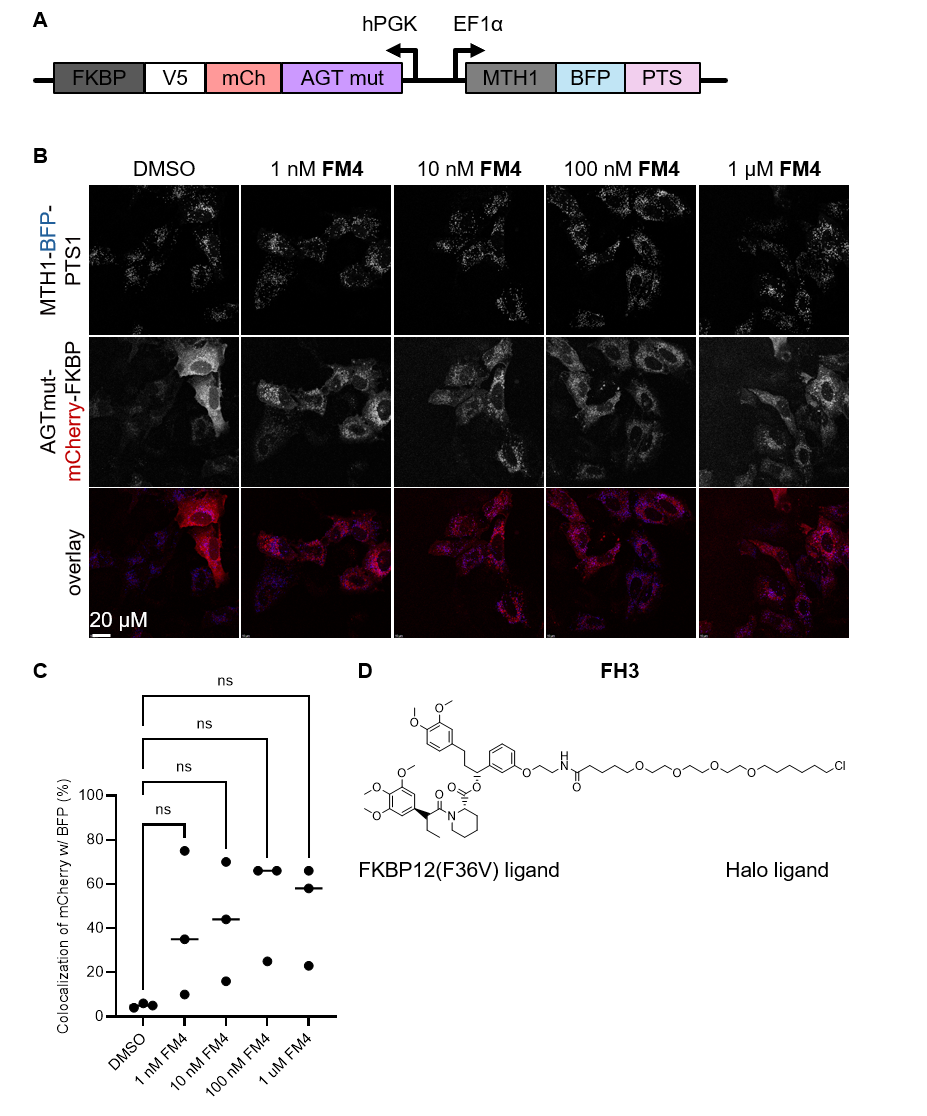

**Figure S16. Peroxisomal RELOTACs can relocalize mutant AGT to peroxisomes, related to Figure 4.**

**A)** Plasmid map of the mCherry-tagged AGT mutant construct integrated into stable U2OS cells, which were also used in the proceeding commercial glycine assay in Figure 4G and outsourced metabolomics in Figure S18. This construct was also used to generate stable HEK293T cells that were used for biochemical peroxisome isolation experiment in Figure 4F. **B)** Representative images of fixed stable U2OS cells expressing AGTmutant-mCherry-FKBP and MTH1-BFP-PTS1 upon 24 hours of treatment with various FM4 concentrations. Top row: BFP channel. Middle row: mCherry channel. Bottom row: overlay of mCherry and BFP channels. **C)** Percentage of mCherry colocalized with BFP calculated using Imaris software. Each dot represents the quantification from one image, and line indicates median. Significance calculated via one-way ANOVA, ns = not significant. **D)** Structure of FH3, a control molecule used in Figures 4G and 5D and Figure S21.

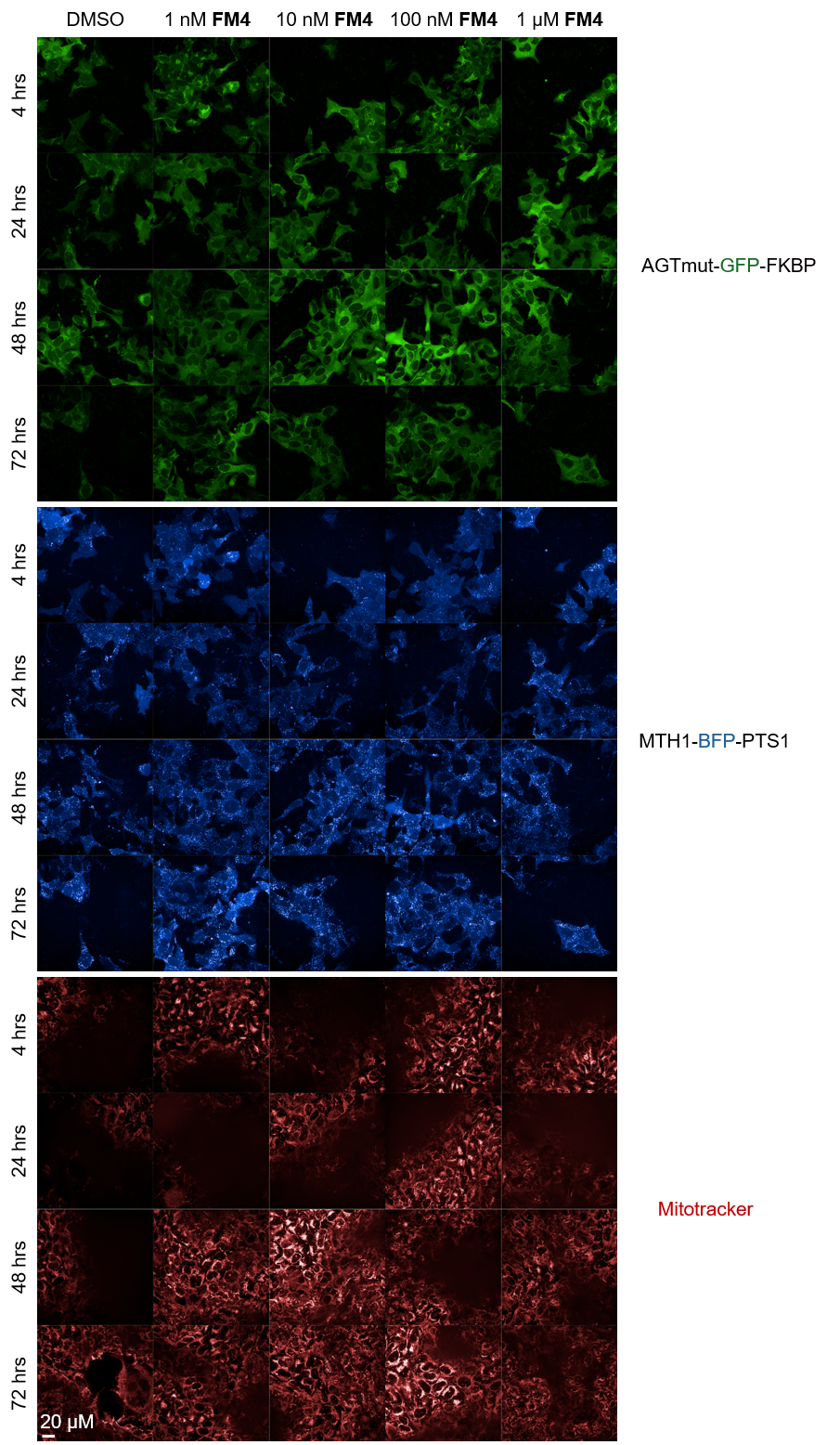

**Figure S17. Live cell imaging shows peroxisomal RELOTACs can relocalize mutant AGT to peroxisomes, related to Figure 4.**

Representative live cell images of stable U2OS cells expressing AGTmutant-GFP-FKBP and MTH1-BFP-PTS1 after treatment with FM4 at the various concentrations and time points indicated. Top group: GFP channel. Middle group: BFP channel. Bottom row: Mitotracker channel.

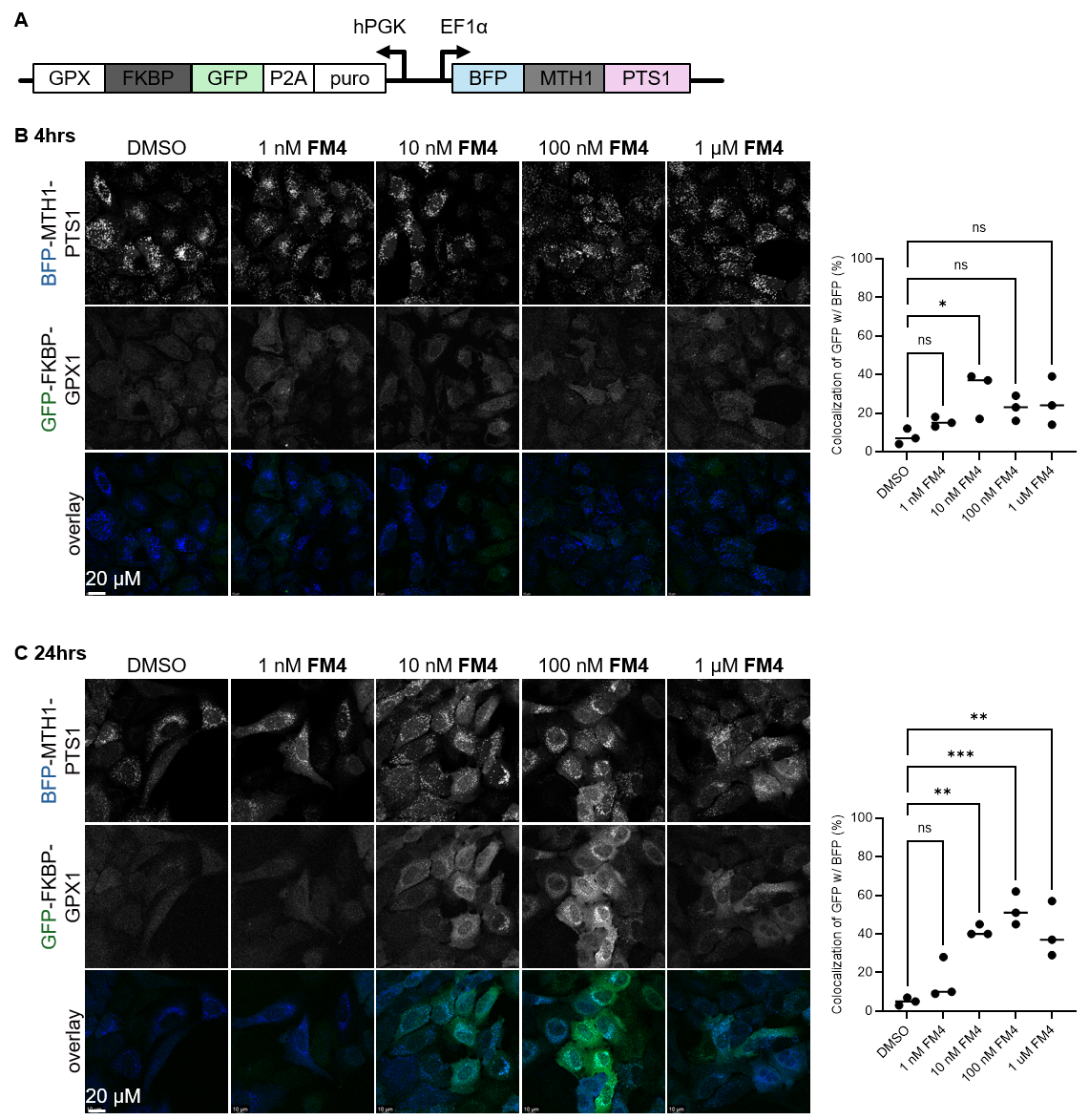

**Figure S18. Peroxisomal RELOTACs can relocalize GPX1 to peroxisomes, related to Figure 5.**

**A)** Plasmid map of the GPX RELOTAC construct integrated into stable cells. **B,C)** Representative images of fixed stable U2OS cells expressing GFP-FKBP-GPX1 and BFP-MTH1-PTS1 upon 4 hours **(B)** or 24 hours **(C)** of treatment with various FM4 concentrations. Top row: BFP channel. Middle row: GFP channel. Bottom row: overlay of GFP and BFP channels. Right graph: Percentage of GFP colocalized with BFP calculated using Imaris software. Each dot represents the quantification from one image, and line indicates median. Significance calculated via one-way ANOVA, ns = not significant, ∗ = p ≤ 0.05, ∗∗ = p ≤ 0.01.

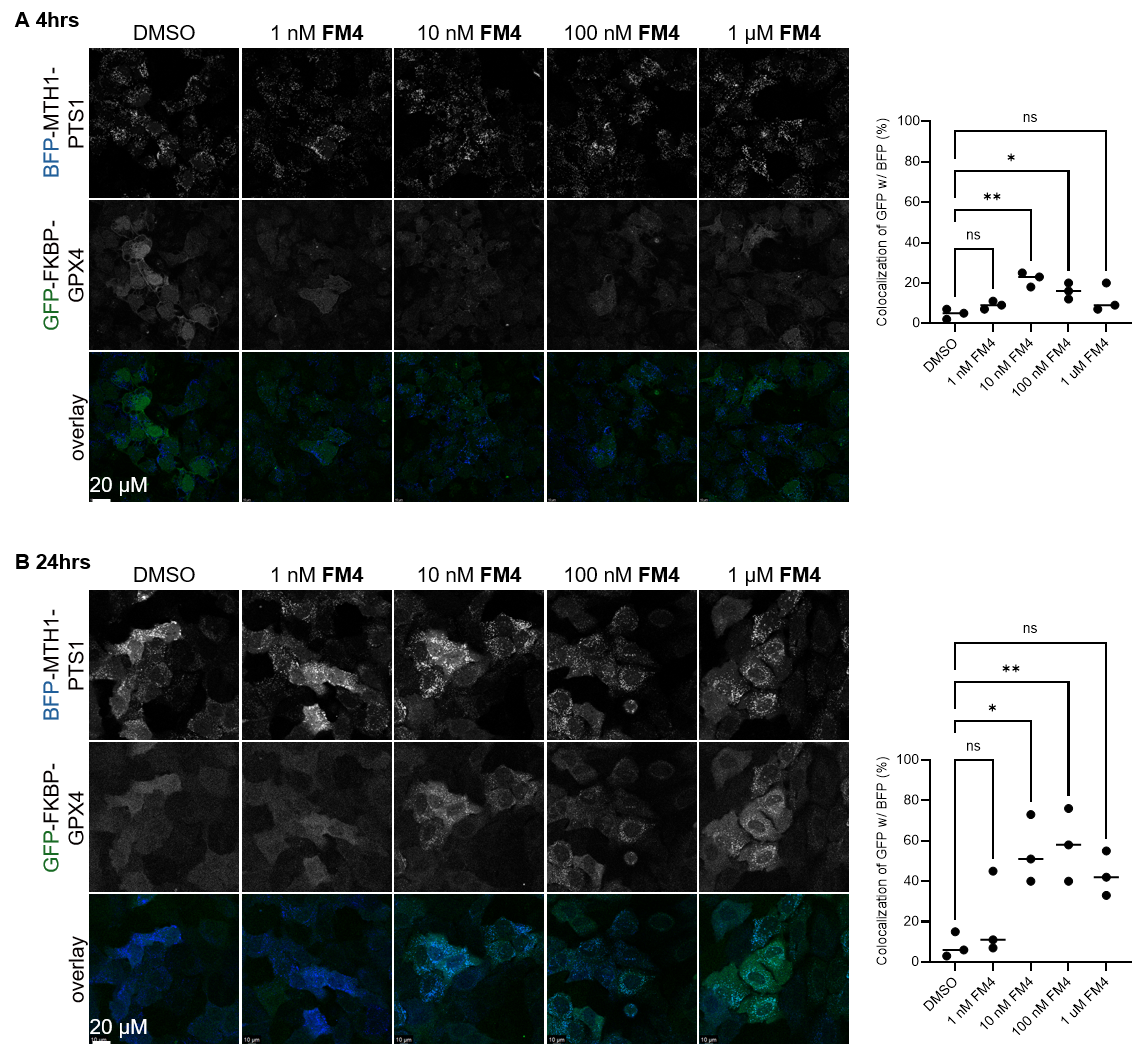

**Figure S19. Peroxisomal RELOTACs can relocalize GPX4 to peroxisomes, related to Figure 5.**

**A, B)** Representative images of fixed stable U2OS cells expressing GFP-FKBP-GPX4 and BFP-MTH1-PTS1 upon 4 hours **(A)** or 24 hours **(B)** of treatment with various FM4 concentrations. Top row: BFP channel. Middle row: GFP channel. Bottom row: overlay of GFP and BFP channels. Right graphs: Percentage of GFP colocalized with BFP calculated using Imaris software. Each dot represents the quantification from one image, and line indicates median. Significance calculated via one-way ANOVA, ns = not significant, ∗ = p ≤ 0.05, ∗∗∗ = p ≤ 0.001.

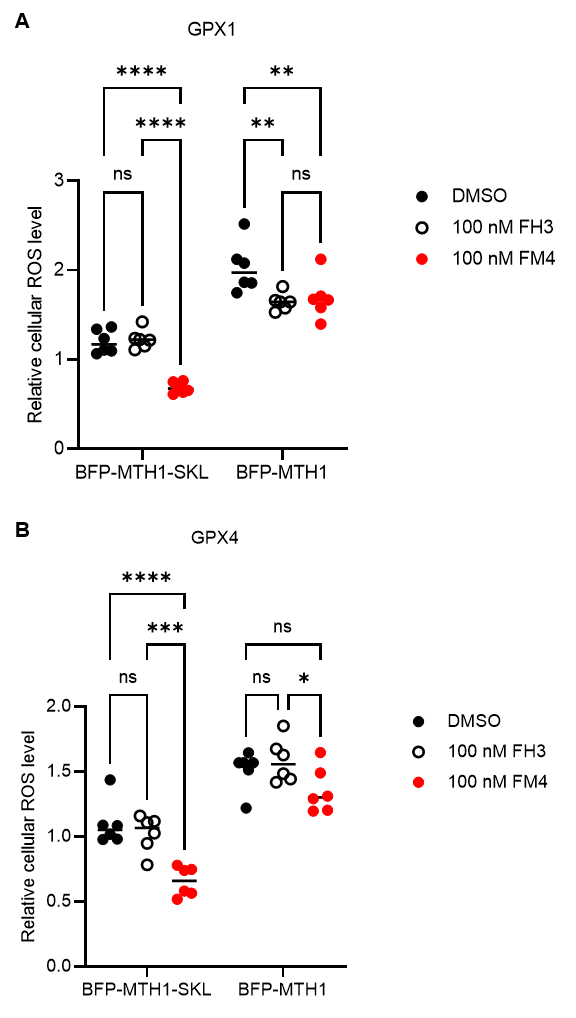

**Figure S20. Relative cellular ROS levels upon GPX peroxisomal relocalization, related to Figure 5.**

Relative cellular ROS levels measured using CellROX Deep Red reagent with stable U2OS cells expressing GFP-FKBP-GPX1 **(A)** or GFP-FKBP-GPX4 **(B)** and BFP-MTH1-PTS1 or BFP-MTH1 treated 24 hours with 115 nM sodium selenite and DMSO control, FH3 control, or FM4. Each dot represents a biological replicate, and line indicates median. Significance calculated via two-way ANOVA, ns = not significant, ∗ = p ≤ 0.05, ∗∗ = p ≤ 0.01, ∗∗∗ = p ≤ 0.001, ∗∗∗∗ = p ≤ 0.0001.

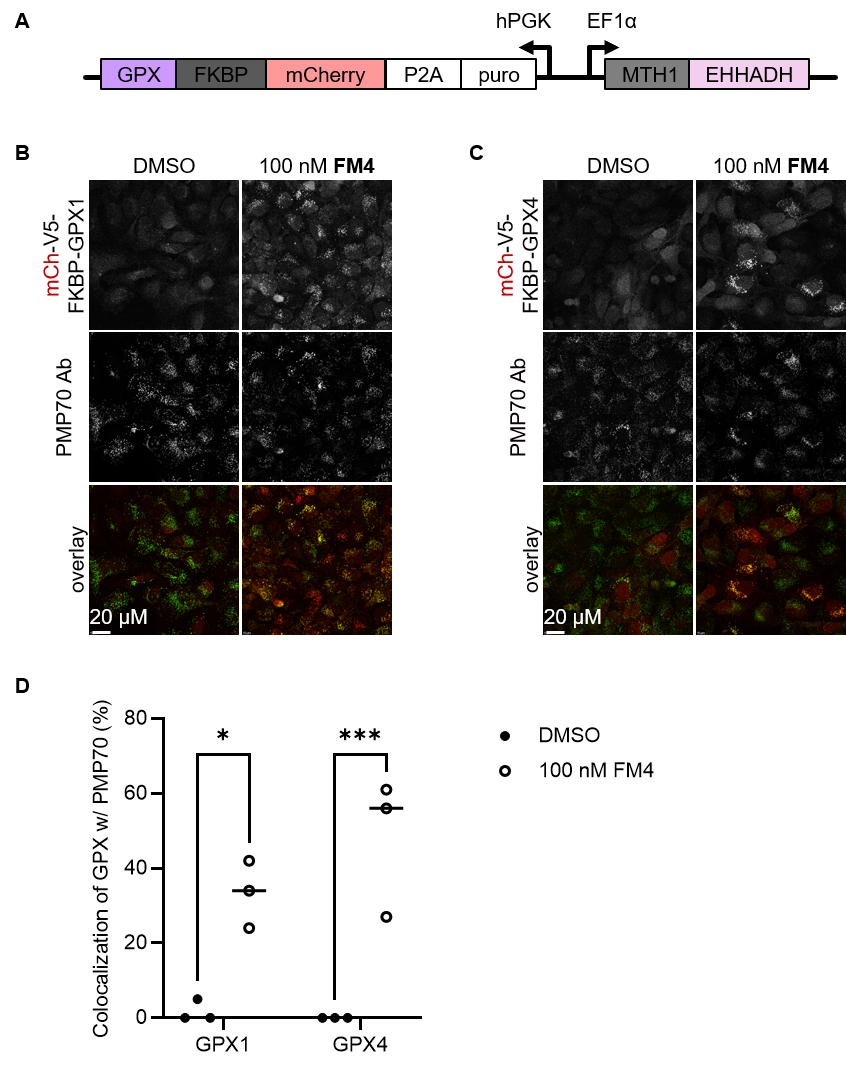

**Figure S21. Validation of peroxisomal relocalization of GPX RELOTAC constructs used in Figure 5E and Figures S19-S21.**

**A)** Plasmid map of the GPX RELOTAC construct integrated into the U2OS stable cells used in Figure 5E and Figures S19-21. **B,C)** Representative immunofluorescence images of stable U2OS cells expressing MTH1-EHHAHD and GFP-FKBP-GPX1 **(B)** and GFP-FKBP-GPX4 **(C)** upon 24 hours of treatment with DMSO or 100 nM FM4. Top row: 594 channel, which reads out a mouse V5 antibody plus anti-mouse 594 secondary antibody. Middle row: 488 channel, which reads out a rabbit PMP70 antibody plus anti-rabbit 488 secondary antibody. Bottom row: overlay of 488 and 594 channels. **D)** Percentage of GPX colocalized with PMP70 calculated using Imaris software. Each dot represents the quantification from one image, and line indicates median. Significance calculated via two-way ANOVA, ∗ = p ≤ 0.05, ∗∗∗ = p ≤ 0.001.

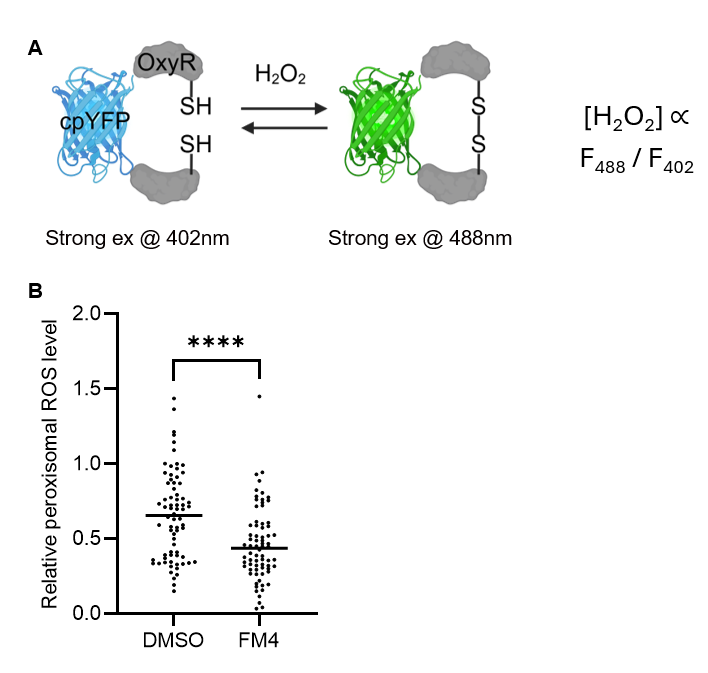

**Figure S22. Peroxisomal ROS levels following GPX relocalization, related to Figure 5.**

**A)** Schematic of how the Hyper7 biosensor works. **B)** Relative peroxisomal ROS levels of 100 peroxisomes based on the F488/F402 ratio produced by the Hyper7-PTS1 biosensor in cells from Figure S21C treated 24 hours with 115 nM sodium selenite, 5 mM CAT inhibitor, and DMSO control or FM4. Each dot represents the quantification of signal from one peroxisome, and line indicates median. Significance calculated via unpaired t-test, ∗∗∗∗ = p ≤ 0.0001.

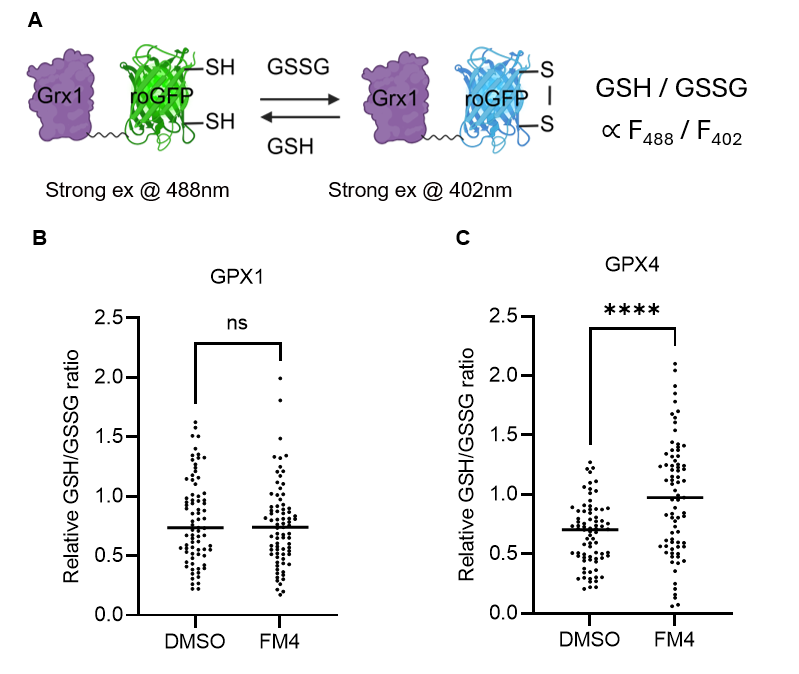

**Figure S23. Peroxisomal GSH:GSSG ratio following GPX relocalization.**

**A)** Schematic of how the Grx1-roGFP biosensor works. **B,C)** Relative peroxisomal GSH:GSSG ratio of 100 peroxisomes based on the F488/F402 ratio produced by the Grx1-roGFP-PTS1 biosensor in cells from Figure S21B **(B)** or Figure S21C **(C)** treated 24 hours with 115 nM sodium selenite, 5 mM CAT inhibitor, and DMSO control or FM4. Each dot represents the quantification of signal from one peroxisome, and line indicates median. Significance calculated via unpaired t-test, ns = not significant, ∗∗∗∗ = p ≤ 0.0001.
