## Supplementary material for "Peroxisomal RELOTACs use chemically induced proximity to redirect protein localization and rewire cellular function": Methods

STAR Methods

Key resources tables

| Antibodies | Source | Identifier |
| --- | --- | --- |
| Rabbit anti TagFP | Abnova | RAB07364.100 UG |
| Mouse anti V5 | Invitrogen | R96025 |
| Rabbit anti catalase | Cell Signaling Technology | 12980S |
| Rabbit anti SCP2 | Proteintech | 23006-1-AP |
| Rabbit anti PEX19 | Abcam | Ab137072 |
| Rabbit anti PMP70 | Abcam | Ab3421100UG |
| Rabbit anti GAPDH | Cell Signaling Technology | CST 2118 |
| Mouse anti LAMP1 | Cell Signaling Technology | CST 15665 |
| Anti-rabbit IgG, HRP-linked | Cell Signaling Technology | 7074P2 |
| Anti-mouse IgG, HRP-linked | Cell Signaling Technology | 7076P2 |
| Anti-rabbit IgG, Alexa Fluor 488 linked | ThermoFisher | A-21206 |
| Anti-mouse IgG, Alexa Fluor 488 linked | ThermoFisher | PIA32766 |
| Anti-rabbit IgG, Alexa Fluor 594 linked | ThermoFisher | PIA32754 |
| Anti-mouse IgG, Alexa Fluor 594 linked | ThermoFisher | A-11005 |

| Chemicals | Source | Identifier |
| --- | --- | --- |
| Puromycin | Gibco | A11138-03 |
| Blasticidin | Gibco | A11139-03 |
| M3814 | Selleckchem | S8586 |
| FM4 | <https://doi.org/10.1016/j.chembiol.2025.02.002> | N/A |
| FM2 | <https://doi.org/10.1016/j.chembiol.2025.02.002> | N/A |
| FH3 | Internally made but commercially available | CAS 2128298-81-5 |
| Mandipropamid | Sigma | 32805 |
| CellROX Deep Red Reagent | Invitrogen | C10422 |
| DMSO | Sigma | D2650-100mL |
| MitoTracker | Invitrogen | M22426 |

| Commercial assays | Source | Identifier |
| --- | --- | --- |
| Glycine Assay Kit (Fluorometric) | Abcam | AB211100100TEST |

| Cell lines | Source | Identifier |
| --- | --- | --- |
| Human: HEK293T | ATCC | CRL-3216 |
| Human: HeLa | ATCC | CCL-2 |
| Human: U2OS | ATCC | HTB-96 |

Experimental model details

Cell lines

Cell lines were from ATCC (HEK293T (CRL-3216), HeLa (CCL-2), U2OS (HTB-96)) and were grown in DMEM (Gibco Cat. #11965084) supplemented with 10% FBS (Gibco Cat. # A3840102) and 1% penicillin/streptomycin (Gibco Cat. # 15070063). Stable cell lines were generated by integration at the AAVS1 locus. Stable cell lines expressing HA-tagged PEX26 were generated by subsequent lentiviral transduction.

Method details

Plasmids and reagents

Plasmids were either obtained from Genscript or made by Gibson Assembly (NEB E2611L) cloning of Q5 (NEB M0492L) generated PCR products and subsequent transformation into 10-beta E. coli cells (NEB C3019H) followed by Sanger sequence verification of colonies. See supplementary table 1 for sequences.

Cell line engineering

Stable cell lines were made using AAVS1 incorporation. On Day 1, 0.5*10^6 wildtype cells were seeded into a 12-well plate in DMEM + 10% FBS without antibiotics. On Day 2, cells were transfected using Lipofectamine 3000 (Invitrogen Cat. # L3000015) according to the manufacturer’s instructions (0.6 μg of insert plasmid, 0.4 μg of Cas9 plasmid, 100 μL of OptiMem (Gibco Cat. # 31985062), 1 μL of P3000, and 1.5 μL of Lipofectamine 3000). On Day 3, cells were passaged into one well of a 6-well plate in DMEM + 10% FBS without antibiotics along with 1 μM M3814 (Selleckchem S858610M/1ML) to improve integration. On Day 5, the medium was replaced with DMEM + 10% FBS + 1 μg/mL puromycin (Gibco A11138-03). Cells were passaged in medium containing 1 μg/mL puromycin and subsequently sorted by flow cytometry for the appropriate fluorescent protein expression before use.

For the stable cells expressing an additional HA-tagged PEX26, stable cells expressing the RELOTAC construct were first made via AAVS1 incorporation as described above. These cells were then infected with lentivirus that was obtained from VectorBuilder. To do this, a “reverse transduction” was performed where various lentivirus amounts were added to wells in a 6-well plate along with 0.5 mL DMEM + 10% FBS + 10 μg/mL polybrene. 50,000 cells in 1 mL DMEM + 10% FBS + 10 μg/mL polybrene (provided by Vectorbuilder) were then added to each well. Two days later, the media was replaced with DMEM + 10% FBS + 1 μg/mL puromycin. Three days later, the media was replaced with DMEM + 10% FBS + 1 μg/mL puromycin + 5 μg/mL blasticidin (Gibco A11139-03). Cells continued to be passaged in DMEM + 10% FBS + 1 μg/mL puromycin + 5 ug/mL blasticidin and were sorted later by flow cytometry for mCherry, BFP, and GFP positive signal.

Confocal microscopy experimental preparation

Cells were seeded into either Cellvis 96-well glass bottom black-walled plates (Cellvis P961.5HN) at a density of 0.01*10^6 cells per well or iBidi 8-well u-Slides (Ibidi USA 80806) at a density of 0.03*10^6 cells per well. Media was replaced with compound containing-media the following day. If cells were imaged live, FluoroBrite DMEM (Gibco A1896701) plus 10% FBS was used. If cells were fixed before imaging, they were first washed 1x with DPBS (Gibco 14190136) prior to fixation with 4% PFA (ThermoFisher 047392.9M) for 2 minutes at 37°C then washed again 1x with DPBS.

Confocal microscopy with the Leica SP8

Plates were imaged using a 63x/1.30 NA glycerol immersion objective lens on an inverted Leica TCS SP8 confocal microscope. Images were analyzed using Huygens Professional and Imaris software.

Confocal microscopy with the Opera Phenix

For live cell imaging, the Opera Phenix settings of heating to 37°C and 5% CO_2_ were turned on 1 hour prior to imaging. Plates were imaged using a 63x water immersion objective lens, and images were analyzed using Signals Imaging Artist (version 1.4).

All time course imaging was done with the Opera Phenix. The day prior to imaging, cells were seeded into a Cellvis 96-well glass bottom black plate at a density of 0.01*10^6 cells per well. The following day, the Opera Phenix settings of heating to 37°C and 5% CO_2_ were turned on 1 hour prior to imaging. After setting up the acquisition settings, FM4 was then added to the wells, the time course imaging protocol was run, with the first image being immediately acquired and additional images automatically acquired at given intervals. Images were analyzed using Revvity Image Artist.

Immunofluorescence

Cells were seeded into Lab-TekII Chamber Slide System 8 Well Glass Slides (ThermoFisher 154534) at a density of 0.03*10^6 cells per well. If applicable, media was replaced with DMSO or hSM compound containing-media the following day. The next day, cells were washed 1x with DPBS, fixed with 4% PFA at 37°C for 2 minutes, washed 1x with DPBS, and then permeabilized with 0.1% Triton X-100 (ThermoFisher A16046.AE) in DPBS for 20 min. Cells were then incubated in blocking buffer (10% FBS in DPBS) for 1 hour at room temperature. Incubations with the primary (1:1000) and secondary (1:2000) antibodies were then done in blocking buffer for 1 hour each at room temperature with three DPBS washes between incubations. The chamber slide was disassembled and 1 drop of Prolong Diamond Antifade Mount (Invitrogen P36965) was added to each sample, then a coverslip (ThermoFisher 12545F) was added on top. The cells were left to dry overnight at 4°C in the dark and then warmed to room temperature and imaged the following day.

Protease protection assay for immunofluorescence

Cells were seeded into Lab-TekII Chamber Slide System 8 Well Glass Slides (ThermoFisher 154534) at a density of 0.03*10^6 cells per well. Media was replaced with DMSO or hSM compound containing-media the following day. The next day, cells were placed on ice and washed 2x with cold DPBS, and 6.5 µg/mL digitonin (Invitrogen BN2006) in DPBS was added to the appropriate wells and incubated on ice for 15 min. Cells were washed 2x with cold DPBS, and 1 µg/mL proteinase K (Invitrogen AM2546) in DPBS was to the appropriate wells and incubated on ice for 10 min. Cells were then fixed with 4% PFA at 37°C for 2 minutes, washed 1x with DPBS, and then permeabilized with 0.1% Triton X-100 in DPBS for 20 min. Cells were then incubated in blocking buffer (10% FBS in DPBS) for 1 hour at room temperature. Incubations with the primary (1:1000) and secondary (1:2000) antibodies were then done in blocking buffer, each for 1 hour incubations at room temperature with 3x washes with DPBS between incubations. The chamber slide was disassembled and 1 drop of Prolong Diamond Antifade Mount was added to each sample, then a coverslip was added on top. The cells were left to dry overnight at 4°C in the dark and then warmed to room temperature and imaged the following the day.

Crude peroxisome isolation

On day 1, stable HEK293T cells were passaged into two 15 cm plates at a density of 5*10^6 cells per plate. On day 2, the media was replaced with media containing 100 nM FM4 for one and media with DMSO as a control for the other. On day 3, cells were trypsinized with TrypLE Express (Gibco 12605036) then centrifuged for 5 min at 500g. The supernatant was discarded, each cell pellet was resuspend cells in 1 mL of cold DPBS, and samples were kept on ice thereafter.

A 10 µL aliquot of each sample was added to 100 μL of 1x passive lysis buffer (Promega Dual-Luciferase™ Reporter (DLR™) Assay System Passive Lysis 5X Buffer, ThermoFisher PR-E1941), and after 10 min on ice, it was centrifuged at 20,000g for 10 min at 4°C, and the supernatant was saved for immunoblotting.

The remainder of the sample was homogenized with 15 strokes of a Dounce Tissue Grinder Tube (Sigma T0566) and Dounce Tissue Grinder Pestle (Sigma P1235). It was then centrifuged at 1000g for 2 min at 4°C. The supernatant was then used in further purification with anti-HA beads or in a protease protection assay.

Peroxisome isolation with anti-HA beads

This protocol is modified from the one published by Ray et al. Briefly, after crude peroxisome isolation, the supernatant after homogenization and centrifugation was then incubated with 50 µL of Thermo Scientific™ Pierce™ Anti-HA Magnetic Beads (ThermoFisher PI88836) that had been prewashed with cold DPBS three times. Samples were rocked at 4°C for 3.5 min and then washed 3x with DPBS using an Invitrogen™ DynaMag™- Spin Magnet (ThermoFisher 12320D), with tubes being exchanged for new ones after the first and last wash. Beads were resuspended in 100 μL of 1x passive lysis buffer, kept on ice for 10 min, then separated from the supernatant using the DynaMag Spin Magnet. The supernatant was then centrifuged at 20,000g for 10 min at 4°C, and the supernatant was saved for immunoblotting.

Protease protection assay for immunoblotting

To perform a protease protection assay, a given sample was split in half, and for every 40 μL of sample, 1 μL of 10 mg/mL proteinase K solution (Invitrogen AM2546) was added to one half of the sample. Samples were incubated on ice for 40 min then 1/10^th^ of the sample volume of 0.1M PMSF (ThermoFisher 36978) was added to the sample and incubated for 2 min on ice. 1/5^th^ sample volume of 5x passive lysis buffer was added to the sample and incubated on ice for 10 min. The sample was then centrifuged at 20,000g for 10 min at 4°C, and the supernatant was saved for immunoblotting.

Immunoblotting

NuPAGE LDS sample buffer (Invitrogen NP0007) and NuPAGE Sample Reducing buffer (Invitrogen NP0004) were added to samples per the manufacturer instructions and heated at 85°C for 5 min. Samples were run on a NuPAGE 4-12% Bis-Tris gel (Invitrogen NP0322BOX) in an Invitrogen Mini Gel Tank with Invitrogen PowerEase Touch 120W as the power source and 1x of NuPAGE MES SDS Running Buffer (20X, Invitrogen NP0002) along with a lane for the SeeBlue Prestained ladder (ThermoFisher 100006636). Proteins were transferred from the gel to an Immobilon-E Transfer Membrane (ThermoFisher IESN08132) using a Trans-Blot Turbo RTA Midi 0.45 µm LF PVDF Transfer Kit (Bio-Rad 1704275). Membranes were blocked with 5% Dry Milk Powder (Research Products International M17200-500.0) in PBST (1xPBS, 0.1% Tween-20) at room temperature for 1 hour. Primary antibody incubation was 1:1000 in 5% milk in PBST at 4°C overnight. Membranes were washed 3x with PBST for 5 min each, then the secondary antibody incubation was 1:3000 in 5% milk in PBST at room temperature for 1 hour. Membranes were washed 6x with PBST for 5 min each, then the SuperSignal West Pico PLUS Chemiluminescent Substrate (ThermoScientific 34580) was added, and membranes were imaged with the Bio-Rad ChemiDoc system.

Glycine quantification by assay kit

Glycine levels were quantified by the Glycine Assay Kit (Fluorescence) (Abcam AB211100100TEST). Stable U2OS cells were passaged into 6-well plates containing antibiotic-free media with DMSO, 100 nM FH3, or 100 nM FM4 at a seeding density of 0.3*10^6 cells/well. The following day, 1 mM of freshly prepared sodium glyoxylate (Sigma G4502) was added to the appropriate wells. The next day, the glycine assay was run according to manufacturer instructions. Briefly, cells were trypsinized with 1 mL TrypLE Express, centrifuged for 5 min at 500g at 4°C, washed 1x with 0.25 mL cold DPBS, centrifuged for 5 min at 500g at 4°C, resuspended in 0.25 mL of Assay Buffer 58, and incubated on ice for 10 min. They were then centrifuged for 10 min at 10,000g at 4°C, and the supernatants were transferred to the appropriate wells in a Cellvis 96-well glass bottom black-walled plate for the assay. Fluorescence was measured at an excitation of 525 nm and an emission of 587 nm using a SpectraMax M3 plate reader. Data was analyzed in Excel and graphed in GraphPad Prism.

Glycine quantification by semi-quantitative metabolomics

On day 1, stable U2OS cells were passaged into 15 cm plates containing antibiotic-free media with DMSO or 100 nM FM4 at a seeding density of 5*10^6 cells/plate. The following day, 1 mM of freshly prepared sodium glyoxylate was added to the appropriate plates. The next day, cells were trypsinized with 10 mL TrypLE Express, centrifuged for 5 min at 500g at 4°C, washed 1x with 1 mL cold DPBS, and centrifuged for 5 min at 500g at 4°C. After removing the supernatant, the cell pellets were then frozen at -80°C. Samples were sent on dry ice to Creative Proteomics for semi-quantitative glycine quantification using UPLC-MS/MS. Three biological replicates for each condition tested were sent.

Cellular ROS assays using CellROX Deep Red

On day 1, cells were passaged into a Cellvis 96-well glass bottom black-walled plate at a seeding density of 0.01*10^6 cells/well in antibiotic-free media. On day 2, cells were treated with DMSO, 100 nM FH3, or 100 nM FM4 along with 115 nM sodium selenite (Sigma S9133). On day 3, ROS was measured using the Invitrogen™ CellROX™ Deep Red Reagent, for oxidative stress detection (ThermoFisher C10422), according to the manufacturer instructions. Briefly, cells were washed 1x with DPBS, then 2.5 uM CellROX™ Deep Red in DPBS was added, and the cells were incubate at 37°C for 30 min. The cells were then washed 3x with DPBS then Cy5 and FITC fluorescence was measured using an Envision plate reader. Data was analyzed in Excel and graphed in GraphPad Prism.

Peroxisomal hydrogen peroxide and glutathione assays

On day 1, stable U2OS cells were seeded into an iBidi 8-well u-Slide (Ibidi USA 80806) at a density of 0.03*10^6 cells/well in antibiotic-free media. On day 2, cells were transfected with the Hyper7-PTS1 or Grx1-roGFP-PTS1 plasmids (250 ng/well) using the Transit-LT1 Transfection Reagent (Mirus Bio MIR 2304) according to the manufacturer’s instructions (250 ng plasmid, 1.8 µL transfection reagent, 30 µL OptiMem per well). On day 3, media was replaced with antibiotic-free, complete FluoroBrite DMEM containing 115 nM sodium selenite and DMSO or 100 nM FM4. Four hours later, 5 mM of catalase inhibitor (3-Amino-1,2,4-triazole, Sigma A8056-10G) was added to each well. On day 4, cells were imaged live with the Leica SP8 using excitation with 405 nm and 488 nm laser lines combined with 490-560 nm emission as well as an mCherry acquisition setting. The Hyper7 or roGFP 488/405 emission ratio was analyzed using ImageJ and graphed in GraphPad Prism.

Quantification and Statistical Analysis

Statistical analyses were performed using GraphPad Prism 10 with the corresponding statistical method used listed under each figure. Data are shown as median ± standard deviation with the following abbreviations used: ns = not significant, ∗ = p ≤ 0.05, ∗∗ = p ≤ 0.01, ∗∗∗ = p ≤ 0.001, ∗∗∗∗ = p ≤ 0.0001.

Images were quantified using Imaris (version 10.0.0), Huygens Professional (version 25.04), Revvity Image Artist (Version 1.5.3.4681), and ImageJ (1.54g) software using their standard colocalization modules with the method used being listed under each figure and in the Method Details section.
